# Molecular farming of bioactive lactoferrin in soybean seeds

**DOI:** 10.64898/2026.12.22.774673

**Authors:** Viviane Lanquar, Michi Izumi-Willcoxon, Steven Gruver, Ryan Pace, Daniel Caddell, Mandy Chan, Leyla Hathwaik, Camilla Herold, Yanming Luo, Tai Minh, Minh Nguyen, Yaxin Wang, Yuanyi Wang, Emilie Xie, Chris Bruining, Pauline van Leusden, Matthias D. Eisner, Magi El-Richani

## Abstract

Lactoferrin is an iron-binding protein with multiple functions, including roles in immune response and antioxidant activity. It has attracted growing interest because of its benefits for human health. Here we report the expression and characterization of bovine lactoferrin in soybean seeds. In-depth analysis of the transgenic plants and the purified protein demonstrates that soybean is an attractive platform for producing bioactive bovine lactoferrin, either as a purified ingredient or within a finished food product. These results support plant molecular farming as a scalable and potentially more sustainable alternative to conventional lactoferrin production.

## 1 Introduction

Lactoferrin, serum transferrin and ovotransferrin are bilobal, iron-binding proteins belonging to the transferrin family. Phylogenetic and structural analyses indicate that they arose from a common ancestral iron-binding protein and subsequently diverged to fulfill distinct physiological roles (Lambert et al., 2005; Mohd-Padil et al., 2013; Hughes and Friedman, 2014). Unlike other transferrins, lactoferrin has a broad biological repertoire spanning metal metabolism and innate immunity, including antimicrobial, immunomodulatory, anti-inflammatory, and antioxidant activities. The prominence of lactoferrin in protective secretions, and its diverse biological activities, have made it a protein of considerable interest for nutritional, biomedical, and biotechnological applications, as reviewed extensively in the literature, e.g. (Gonzalez-Chavez et al., 2009; Cao et al., 2022; Kowalczyk et al., 2022; Dyrda-Terniuk and Pomastowski, 2023; Demir et al., 2025; Kim et al., 2025; Rizzi et al., 2025; Rosa et al., 2025). Milk is the only significant source in the human diet, yet its concentration is relatively low and is further reduced by heat processing. These properties have motivated sustained efforts to develop scalable recombinant production platforms capable of delivering bioactive lactoferrin at industrial scale.

At the molecular level, lactoferrin is a ~80 kDa, positively charged, glycosylated protein with two homologous lobes, each capable of binding one ferric iron ion. Upon iron binding, the protein undergoes a conformational transition between an open, iron-free (apo) form and a closed, iron-saturated (holo) form (Moore et al., 1997; Baker and Baker, 2012). Lactoferrin contains numerous disulfide bonds (with reports of about 16–17 depending on species/source) and N-linked glycans, whose number and occupancy can vary depending on species or lactation stage. In bovine lactoferrin, four of five potential N-glycosylation sites are generally occupied, while the fifth site shows lactation-dependent partial occupancy [reviewed in (Figueroa-Lozano et al., 2018)]. These post-translational modifications contribute to its proper folding as well as resistance to denaturation and proteolysis (Karav et al., 2017; Dyrda-Terniuk and Pomastowski, 2023). Lactoferrin stability and proteolytic resistance have also been linked to its iron-saturation state (Sreedhara et al., 2010; Barros et al., 2021). Together, these structural features and post-translational modifications are important determinants of lactoferrin biological activity, and must therefore be considered when developing recombinant production systems.

Commercial lactoferrin is predominantly obtained from dairy streams, such as bovine milk and cheese whey, where it occurs at low concentrations (0.02–0.35 g/L) (Dyrda-Terniuk and Pomastowski, 2023). Industrial recovery depends on multi-stage purification processes, combining cation-exchange chromatography, ultrafiltration, and polishing steps to achieve the required purity. These operations are technically demanding and cost-intensive, and production is constrained by the availability and variability of animal-derived raw materials (Krolitzki et al., 2022; Dyrda-Terniuk and Pomastowski, 2023; Kaczmarek et al., 2025; Serban et al., 2025). In addition, ethical and sustainability considerations have motivated the search for recombinant alternatives.

A range of heterologous expression platforms, including microbial (e.g., *Escherichia coli, Pichia pastoris*) and mammalian cell systems, have been explored. Microbial hosts offer high production rates and relatively simple upstream processing (Lu et al., 2024; Skoog et al., 2025); however, proper folding and post-translational modification remain challenging, and large-scale fermentation is capital-intensive, with scalability limitations for the commercial production of functional proteins (Leman et al., 2023). Mammalian cell cultures can produce bioactive, native-like glycoforms but suffer from limited production efficiency and high costs (O’Flaherty et al., 2020; Schutz et al., 2023).

Plant molecular farming offers a promising alternative to conventional expression systems to produce high-value proteins. This approach addresses several of the technical, economic, and ethical limitations associated with animal-based and microbial production platforms. Plants can function as safe, scalable, and cost-effective bioreactors, capable of synthesizing complex eukaryotic proteins at field scale (Lee et al., 2023; Tuse et al., 2024). Compared with mammalian cell culture, plant systems offer lower production costs and reduced contamination risks, while avoiding ethical and biosecurity concerns linked to animal-derived materials. For seed-based production systems, an additional advantage is the ability to store recombinant proteins in a stable, dry form for extended periods without refrigeration. Nevertheless, expression yield, processing complexity, and host-specific glycosylation constrain the commercial viability of plant-produced biopharmaceuticals.

Recombinant lactoferrin has been successfully produced in several plant species, including tobacco (*Nicotiana tabacum*) (Mitra and Zhang, 1994; Salmon et al., 1998; Zhang et al., 1998), potato (*Solanum tuberosum*) (Chong and Langridge, 2000), rice (*Oryza sativa*) (Nandi et al., 2002), maize (*Zea mays*) (Samyn-Petit et al., 2003), wheat (*Triticum aestivum*) (Han et al., 2012) and barley (*Hordeum vulgare*) (Tanasienko et al., 2011). These studies pursued two distinct objectives: some used lactoferrin as an antimicrobial transgene to confer pathogen resistance on the host plant (Mitra and Zhang, 1994; Zhang et al., 1998; Han et al., 2012; Buziashvili and Yemets, 2023), while others targeted the recovery of lactoferrin itself as a recombinant product (Salmon et al., 1998; Chong and Langridge, 2000; Nandi et al., 2002; Tanasienko et al., 2011). Where characterized in detail, plant-derived lactoferrin displayed functional equivalence to its native human counterpart, including preserved iron-binding capacity, antimicrobial activity, and immunomodulatory properties (Nandi et al., 2002; Suzuki et al., 2003; Miura et al., 2023). Nearly all this work has focused on human lactoferrin, with bovine lactoferrin expressed only in wheat (Han et al., 2012). For commercial-scale production, crop selection is critical. Therefore, an ideal platform should combine high protein expression with accumulation in seeds, which allows stable storage, simple logistics, and a long history of large-scale cultivation.

Among available plant hosts, soybean (*Glycine max*) represents an especially attractive platform for recombinant protein production. As one of the most protein-rich seed crops, with well-established processing infrastructure and cultivation on more than 120 million hectares worldwide, soybean offers substantial agronomic and logistical advantages for molecular farming (Herman and Schmidt, 2015; FAO, 2024). Its genetic stability, self-pollinating nature and robust transformation methods further support its use as a cost-efficient platform for producing functional proteins (Herman and Schmidt, 2015; Vianna et al., 2023). Soybean also offers an interesting commercialization route: because the protein accumulates in an edible seed already used in a wide range of food products, lactoferrin can be purified as an ingredient or carried directly into soy-based foods such as soymilk.

In this study, we report the expression and characterization of recombinant bovine lactoferrin in soybean. We demonstrate that soybean-derived lactoferrin (srbLf) exhibits structural similarity, iron-binding capacity, and biological activity, establishing a foundation for the sustainable and economically viable production of bioactive animal proteins in plants.

## 2 Material and Methods

### 2.1 Cloning Strategy

The coding sequence of bovine lactoferrin (amino acid residues 20–708 on UniProt ID P24627) was codon-optimized for expression in soybean and synthesized commercially (Twist Bioscience). The expression cassette was designed to include a seed-specific promoter (Glycinin 1, Glyma.03G163500), an apoplast-targeting signal peptide (MKVAFAAVLLICLVLSSSLFEVSMA, derived from Glyma.17G237100), and a double terminator. The promoter and terminators used in this construct have been previously described in (Lanquar and El-Richani, 2023; El-Richani et al., 2024).

A modified binary vector, pCAMBIA3300, containing an herbicide selection marker (*Csr1*.*2*; accession no. X51514.1; (Sathasivan et al., 1991)) was linearized, and the lactoferrin expression cassette was introduced using the In-Fusion^®^ cloning system (Takara Bio). The resulting vectors were validated by whole plasmid sequencing using Oxford Nanopore Technologies (Plasmidsaurus) to confirm overall construct integrity and complemented with Sanger sequencing for base-level accuracy.

### 2.2 Plant Transformation

Transformation of *Glycine max* (cultivar SA14-9653C, https://moseed.org/) was performed by modifying the Embryonic Axis (EA) method using *Agrobacterium*-mediated co-cultivation (Aragão et al., 2000; Rech et al., 2008). Elongated shoots from EAs were separated and transferred to a rooting medium that contained Imazapyr (MilliporeSigma). Shoots that formed roots were transferred to Jiffy-7 peat pots for continuing development.

### 2.3 Plant Growth Conditions

Transformed T0 plants were rooted in Jiffy-7 peat pots (Grower Solutions) and acclimated for 14 days on a seedling shelf, then transferred to 1-gallon pots containing BM7 substrate (Berger) in the greenhouse. Seeds of T1 and later generations were germinated in BM7 substrate, and after 14 days seedlings were transferred to 1- or 2-gallon pots containing the same substrate. Plants were grown under a 16 h photoperiod at a target temperature of 28 °C and approximately 35% relative humidity. Natural light was supplemented with overhead Agrolux WEGA Plus R90G5B5 LED fixtures delivering 400 to 800 µmol m^−2^ s^−1^, operating from 1 h before sunrise to 1 h after sunset and whenever natural light fell below 400 µmol m^−2^ s^−1^. Plants were watered daily by irrigation for 3 to 10 min depending on season, with fertilization at each watering using Jack’s 15-5-15 Ca-Mg (J.R. Peters) at 100 ppm N.

### 2.4 ddPCR Copy Number and Zygosity Analysis

Genomic DNA was extracted from the first trifoliate leaves of transgenic soybean events using the Mag-Bind^®^ Plant DNA DS 96 Kit (Omega Bio-Tek) and quantified with a NanoDrop spectrophotometer (Thermo Fisher Scientific). For copy number analysis, ~20 ng of genomic DNA was digested with EcoRI and PstI (New England Biolabs), and used as template in droplet digital PCR (ddPCR) reactions performed on the QX200 system (Bio-Rad). Duplex assays contained FAM-labeled probes specific for the transgene and HEX-labeled probes for the single-copy soybean reference gene Glyma.08G364600. Absolute copy numbers were calculated by comparing target and reference concentrations, and transgene copy number variation (CNV) was classified as CNV = 1 (single copy), CNV = 2 (two copies), or CNV *>* 2 (multiple copies).

### 2.5 Transgene Insertion Site Identification by Whole Genome Sequencing

Genomic DNA was extracted from leaf tissue of homozygous T1 transgenic lines using a cetyltrimethylammonium bromide (CTAB)-based method (https://opsdiagnostics.com/notes/protocols/ctab_protocol_for_plants.htm). Purified DNA was submitted to Psomagen for library preparation and whole-genome sequencing (WGS). Sequencing libraries were prepared using a PCR-free Illumina protocol and sequenced to generate 150-bp paired-end reads at an average genome coverage of 30x. Sequencing reads were aligned to the transgene construct using BWA-MEM. Unmapped reads were removed using SAMtools, and reads spanning transgene-genome junctions were identified and extracted. These junction-spanning reads were then aligned to the soybean (*Glycine max*) reference genome Wm82 available through SoyBase (https://www.soybase.org/resources/genome_info/).

Alignment files were visualized and manually inspected in Geneious Prime v2025.1.2 (https://www.geneious.com/) to assess transgene insertion number, detect vector backbone sequence outside the T-DNA borders, insertion site location, and evaluation of structural changes at the insertion locus. Insertion site was validated by PCR amplification across the transgene-genome junctions followed by Sanger sequencing to confirm the integration site and transgene integrity.

### 2.6 Preparation of Total Soluble Protein Samples

Total soluble proteins were prepared from seed punches taken from individual transgenic seeds. Punches were disrupted by bead beating at 1,500 rpm for 1 min in a Geno/Grinder 2010 (SPEX SamplePrep) with 6 mm steel beads, and the resulting powder was resuspended in 50 mM carbonate-bicarbonate, pH 10.8, 1 mM DTT, 1.3 mM EDTA. The suspension was centrifuged twice at 4,000 × g for 20 min at 4 °C and the supernatant collected. Protein concentration was quantified with the Pierce 660 nm assay (Thermo Scientific) using a bovine serum albumin (BSA) standard curve. Four seeds were analyzed per event during T1 screening, a sampling density selected to accommodate a platform processing approximately 100 events weekly and shown by internal benchmarking to be sufficient for identifying events with consistent expression.

### 2.7 srbLf Detection via Direct ELISA

Plates were coated with 50 ng of protein extract and non-specific binding was blocked with PBS containing 0.05% Tween-20 and 3% BSA. After washing with PBS containing 0.05% Tween-20, the HRP-conjugated detection antibody AB_LTF_1 (HRP anti-lactoferrin antibody, Abcam, dilution 1:30,000) was incubated for 30 min. After washing, 3,3^*′*^,5,5^*′*^-tetramethylbenzidine (TMB) was added, and the reaction was stopped using sulfuric acid. Absorbance was measured at 450 nm using a microplate reader. Protein levels were determined relative to a standard curve generated with bovine milk-derived lactoferrin (MilliporeSigma). Expression was calculated as a percentage of the total soluble protein fraction. Under these conditions, the limit of detection (LOD) for lactoferrin was 0.05 ng.

### 2.8 srbLf Detection via Western Blot Densitometry

Proteins were separated by sodium dodecyl sulfate-polyacrylamide gel electrophoresis (SDS-PAGE) under denaturing and reducing conditions (Bio-Rad) and transferred to PVDF membranes using Trans-Blot^®^ Turbo™ Midi PVDF Transfer Packs (Bio-Rad). Membranes were blocked with 3% BSA in phosphate-buffered saline containing 0.5% Tween-20, incubated with lactoferrin-specific antibody AB_LTF_4 (Fisher Scientific; dilution 1:5000), and probed with a fluorescent goat anti-rabbit IgG secondary antibody (Bio-Rad, dilution 1:5000). Signals were detected using the ChemiDoc™ MP Imaging System (Bio-Rad) and quantified with Image Lab software.

### 2.9 Purification of srbLf

srbLf was extracted from pooled seeds. Seeds were blended with 25 mM sodium carbonate-bicarbonate, pH 10.6, at a 1:7 (w/v) ratio of seed to buffer in a Vitamix blender, and extracted for 30 min. Solid materials were removed by centrifugation at 4,000 × g for 30 min. The pH of the supernatant was then adjusted to 6.5 followed by centrifugation at 20,000 × g for 30 min, and the clarified supernatant was collected as feedstock.

The clarified extract was loaded onto a chromatography column packed with cation exchange resin (Seplife LXPM SP5504C; Sunresin Life Science). Unbound proteins were washed off with mobile phase A (20 mM Tris-HCl, pH 7.5), and lactoferrin was eluted with 750 mM NaCl in mobile phase

A. Fractions containing lactoferrin were concentrated and desalted by tangential flow filtration. The final samples were lyophilized and stored at −80 °C until use.

Purification was monitored by SDS-PAGE. Total protein concentration was determined using the Pierce™ 660 nm Protein Assay Reagent (Thermo Fisher Scientific), and 500 ng of total protein was loaded per lane for SDS-PAGE followed by Coomassie Blue staining. For Western blot, 10 ng per lane was loaded.

### 2.10 HPLC Analysis

The purity of the recovered lactoferrin was analyzed by high-performance liquid chromatography (HPLC). Protein samples were analyzed on an Agilent Chemstation Model 1200 equipped with a diode-array detector. Reversed-phase (RP) separation was performed on a ZORBAX 300 StableBond C8 column (4.6 × 250 mm, 5 µm; Agilent). The mobile phases were composed of solvent A (0.1% trifluoroacetic acid [TFA] in HPLC-grade water) and solvent B (100% acetonitrile, 0.1% TFA). Samples were diluted in mobile phase A and residual solids were removed by centrifugation. Approximately 500 ng of protein was injected in a 20 µL volume. A linear gradient from 0% to 100% solvent B was applied over 20 min at a flow rate of 1.0 mL/min. The column temperature was maintained at 40 °C and ultraviolet absorbance was monitored at 220 and 280 nm using a diode-array detector.

### 2.11 Intact Mass

srbLf and commercial bLf (Lactoferrin Co.) were injected onto an Ultra C4 column (5 µm, 50 × 1.0 mm; Restek) with a Waters H-Class UPLC system (Waters). The eluted protein was introduced into a Waters Synapt G2-Si mass spectrometer equipped with a dual orthogonal API source (LockSpray ESI/APCI). The mass spectrometer was operated in positive electrospray ionization (ESI) resolution mode over a mass range of 300–5000 m/z. Instrument parameters were as follows: capillary voltage, 3.0 kV; sampling cone voltage, 78 V; source temperature, 150 °C; desolvation temperature, 550 °C; desolvation gas flow, 300 L/h; and nebulizer pressure, 6.0 bar. The molecular weight of the protein was determined by deconvolution of the acquired spectra using Waters MaxEnt software.

### 2.12 Edman Degradation

For N-terminal sequence analysis by Edman degradation, 10 pmol of srbLf was applied to a Shimadzu PVDF membrane and dried. The membrane was washed with methanol followed by deionized water prior to analysis. N-terminal sequencing was performed using a Shimadzu PPSQ-53A Gradient Protein Sequencer.

### 2.13 Peptide Mapping

Purified srbLf (~0.1 µg) was subjected to in-solution tryptic digestion. Samples were reduced with dithiothreitol, alkylated with iodoacetamide, and digested overnight at 37 °C with sequencing-grade modified trypsin (enzyme-to-substrate ratio 1:50, w/w). The resulting peptides were analyzed by liquid chromatography-tandem mass spectrometry (LC-MS/MS) using a Thermo Scientific Orbitrap Astral™ mass spectrometer. MS/MS spectra were processed using Thermo Scientific Proteome Discoverer™ software, and peptide identification was performed with the CHIMERYS search engine against a composite database containing common contaminants, the expected srbLf sequence, and peptide retention time calibration (PRTC) standards.

### 2.14 Deglycosylation Analysis

To analyze glycosylation, lactoferrin samples were treated with PNGase F and PNGase A (New England Biolabs) following the manufacturer’s instructions. Deglycosylation was evaluated by SDS-PAGE using 4–12% Bis-Tris gels with MES running buffer, followed by staining glycoprotein using the periodic acid-Schiff (PAS) method with the Pierce™ Glycoprotein Staining Kit (Thermo Fisher Scientific). Commercial bovine lactoferrin, bLf (Lactoferrin Co.) was used as a reference control.

### 2.15 In Vitro Pepsin Digestion of Lactoferrin

Purified srbLf and commercial bLf were digested under two conditions, adapted from the INFOGEST 2.0 static *in vitro* digestion method (Brodkorb et al., 2019) and the pepsin resistance protocol used in novel protein safety assessment (Thomas et al., 2004). Lyophilized porcine pepsin (Roche) was reconstituted at 2,500 units/mL in 0.084 N HCl containing 35 mM NaCl, pH 1.2. In the first condition, purified srbLf or commercial bLf was digested at 8 units of pepsin per mg of protein at 37 °C for up to 30 min, with aliquots collected before the addition of pepsin (0 min) and at 15, 30, 60, 90, and 120 s and at 30 min. In the second condition, 1 unit of pepsin per µg of protein was used, a 125-fold higher enzyme-to-substrate ratio, at 37 °C for up to 60 min, with sampling at 0, 0.5, 2, and 60 min. Incubations without pepsin were included as controls. Reactions were quenched by the addition of 200 mM NaHCO_3_ (pH 11). Aliquots were mixed with Laemmli sample buffer, heated at 85 °C for 10 min, and resolved by SDS-PAGE on 4–12% Bis-Tris gels with MES running buffer. Protein bands were visualized with Bio-Safe Coomassie Stain (Bio-Rad). Digestions were performed three times using independent srbLf batches.

### 2.16 Metal Analysis

Purified srbLf, bLf (Lactoferrin Co.), analytical bLf (Supelco, MilliporeSigma) and method blanks were digested in PTFE vessels using 0.25 mL trace metal grade concentrated nitric acid for 2 hours at 95 °C. Digested samples were diluted with deionized water to 2% w/w nitric acid and the concentrations of Mn, Fe, and Zn were determined by inductively-coupled plasma mass spectrometry (ICP-MS) using an indium internal standard. A Thermo X-Series 2 ICP-MS with collision cell technology (CCT) and chilled spray chamber was used in kinetic energy discrimination (KED) mode with 8% hydrogen in helium to reduce interference.

### 2.17 Apo Lactoferrin Preparation

Purified srbLf was reconstituted in Milli-Q water and dialyzed overnight at 4 °C using a Pierce™ Slide-A-Lyzer™ Dialysis Device (molecular weight cutoff [MWCO] 10 kDa) against buffer containing 100 mM citrate buffer and 80 mM NaCl (pH 3.4). Once the sample became colorless indicating loss of ferric iron, it was further dialyzed against Milli-Q water to remove residual salts. The final sample was lyophilized and stored until use.

### 2.18 Antimicrobial Activity Evaluation

The antimicrobial activity of srbLf was evaluated against *Escherichia coli* BL21(DE3) using a disc diffusion assay. *E. coli* was grown in Luria-Bertani (LB) medium at 37 °C overnight and then inoculated into fresh LB medium. Cultures were grown until the cell density reached a 0.5 McFarland standard. Then, 200 µL of the culture was spread evenly onto a Mueller-Hinton agar plate (Hardy Diagnostics).

Lactoferrin samples, including the apo and native form of srbLf as well as commercial bLf (Lactoferrin Co.) and analytical bLf (Supelco, MilliporeSigma), were reconstituted in Milli-Q water to a final concentration of 20 mg/mL and sterilized by filtration through a 0.22 µm PVDF membrane (MilliporeSigma). Sterile 6-mm paper discs (Hardy Diagnostics) were placed on the agar surface. Each test sample was applied in two sequential 50 µL aliquots (100 µL total, corresponding to 2 mg protein per disc), with the disc allowed to dry between applications. Sterile water and kanamycin were included as controls. Plates were incubated overnight at 37 °C. Antimicrobial activity was assessed by measuring the total diameter of the inhibition zone, including the disc.

### 2.19 Antimicrobial Kill Test

Five foodborne pathogens from the Leibniz Institute DSMZ (Braunschweig, Germany) were used: *Escherichia coli* (DSM 916), *Klebsiella pneumoniae* subsp. *pneumoniae* (DSM 744), *Bacillus cereus* (DSM 5), *Staphylococcus aureus* (DSM 87), and *Cronobacter sakazakii* subsp. *sakazakii* (DSM 2029). Freeze-dried cultures were suspended in 5 mL of brain heart infusion broth (BHI, CM1135, Oxoid), aliquoted into cryovials (1 mL), and stored at −20 °C. For each assay, one cryovial was used to inoculate 10 mL of BHI, incubated at 37 °C for 24 h, and serially diluted in phosphate-buffered saline (PBS; P4417, Sigma-Aldrich). Pre-culture viable counts (n = 11) were (4.2 ± 2.1) × 10^8^ CFU/mL for *E. coli*, (1.1 ± 0.3) × 10^9^ for *K. pneumoniae*, (4.6 ± 2.9) × 10^7^ for *B. cereus*, (1.5 ± 0.4) × 10^9^ for *S. aureus*, and (1.4 ± 0.4) × 10^9^ for *C. sakazakii*.

Lactoferrin powders (20 ± 2 mg) were dissolved in 20 mL of deionized (DI) water. For the kill test, 200 µL of a 10^−4^ diluted culture was added to 2 mL of each lactoferrin solution, giving 0.91 mg/mL lactoferrin and approximately 10^3^–10^4^ CFU/mL; inoculated DI water served as the reference. After 30 and 60 min at 37 °C, 200 µL was plated in milk plate count agar (CM0681, Oxoid) using the pour-plate technique with a cover layer and incubated at 37 °C for 48 h. Plates were compared visually against the reference, and colonies were enumerated within the countable range (30–300 CFU per plate). Activity was scored as follows: −, no difference from the reference and no change between 30 and 60 min; +, a difference from the reference and/or between 30 and 60 min; and ++, a marked difference from the reference and between 30 and 60 min, or complete reduction of counts.

### 2.20 Heat Treatment

A 5 mg/mL purified protein solution (native or apo srbLf, or commercial bLf) was prepared in 0.2 M sodium phosphate, pH 8 and allowed to fully solubilize on a shaker for ~10 min. At ambient temperature, 100 µL aliquots were dispensed into temperature-equilibrated 8-tube PCR strips in a thermal cycler (Axygen) and held for either 30 s or 2 min. Samples were then transferred to a second 8-tube PCR strip on ice for at least 1 min for rapid cooling. The cooled samples were diluted to 1 mg/mL in 0.2 M sodium phosphate, pH 8, and filtered through a 13 mm, 0.2 µm PES membrane (Whatman, Cytiva) using a 1 mL Luer-lock syringe.

### 2.21 Heparin Binding Analysis

Filtered lactoferrin samples were loaded onto a 100 µL sample loop on an ÄKTA Pure system (Cytiva) and injected onto a 1 mL HiTrap Heparin Sepharose HP column (Cytiva), both equilibrated with 0.2 M sodium phosphate, pH 8. After washing with 10 column volumes of the same buffer, proteins were step-eluted with 0.30 M, 0.75 M, and 1.0 M sodium chloride for 3.3, 3.3, and 3.4 column volumes, respectively. Peak areas were quantified using Unicorn software v7.5 in Evaluation mode.

Peak areas were normalized to the room-temperature value for each protein and analyzed by two-way ANOVA with replication (protein × temperature, n = 3) using the Excel Analysis ToolPak (Microsoft). Pairwise comparisons between proteins at each temperature were performed using two-sample t-tests assuming unequal variances (Welch’s t-test). Significance was set at p *<* 0.05. Full statistical output is provided in Supplementary File 1.

## 3 Results

### 3.1 Development of Bovine Lactoferrin-Expressing Soybean T0 Lines

An expression cassette encoding bovine lactoferrin was designed using a coding sequence optimized for *Glycine max*. Three codon optimization platforms were compared: GenSmart Codon Optimization (GenScript), Twist Codon Optimization (Twist Bioscience), and the IDT Codon Optimization Tool (Integrated DNA Technologies). The resulting variants were compared using a proprietary algorithm (Lanquar et al., 2024) that predicts mRNA stability and expression potential in soybean seeds, and the highest-scoring sequence was selected. The coding sequence was placed under the control of the seed-specific Glycinin1 promoter (Glyma.03G163500) and fused to an N-terminal apoplast-targeting signal peptide (Glyma.17G237100). The optimized cassette was subsequently cloned into a binary vector and introduced into soybean via *Agrobacterium*-mediated transformation of mature embryonic axes.

Across two independent transformation experiments, a total of 932 explants were infected. From these, 145 T0 putative events (15.6%) were regenerated, of which 56 (6.0% of infected explants; 38.6% of putative events) were successfully transferred to soil. Droplet digital PCR (ddPCR) analysis confirmed transgene integration in 49 events (87.5% of soil-established plants). Copy number analysis revealed that 19 lines (38.8% of ddPCR-positive events) contained a single copy of the transgene (Copy number variation, CNV = 1), 13 lines (26.5%) contained two copies (CNV = 2), and 17 lines (34.7%) carried more than two copies (CNV *>* 2) (Table 1).

**Table 1.** Summary of soybean transformation and molecular characterization of lactoferrin expression cassette.

| **Total explants infected** | **Putative events** | **Events to soil** |  |  |  |  |
|  |  | **Events to soil** | **ddPCR+** | **CNV = 1** | **CNV = 2** | **CNV > 2** |
|---|---|---|---|---|---|---|
| 932 | 145 (15.6%) | 56 (6.0%) | 49 (87.5%) | 19 (38.8%) | 13 (26.5%) | 17 (34.7%) |

### 3.2 Expression analysis of bovine lactoferrin in soybean seeds

Of the 19 confirmed single-copy T0 events (CNV = 1, hemizygous), 11 were selected for srbLf protein expression analysis. Four seeds per event were harvested approximately 90 days after transfer to the greenhouse and analyzed by ELISA. Because the T0 parents were hemizygous, T1 seeds were expected to segregate, with roughly one quarter carrying no transgene, so variation in expression between seeds of the same event, including seeds with no detectable srbLf, was anticipated. ELISA values are shown in Figure 1A. Expression levels varied by line and by seed, with the highest values reaching up to 1.6% of total soluble protein. No signal was detected in any of the four seeds for event EB000490.020.

**Figure 1.**
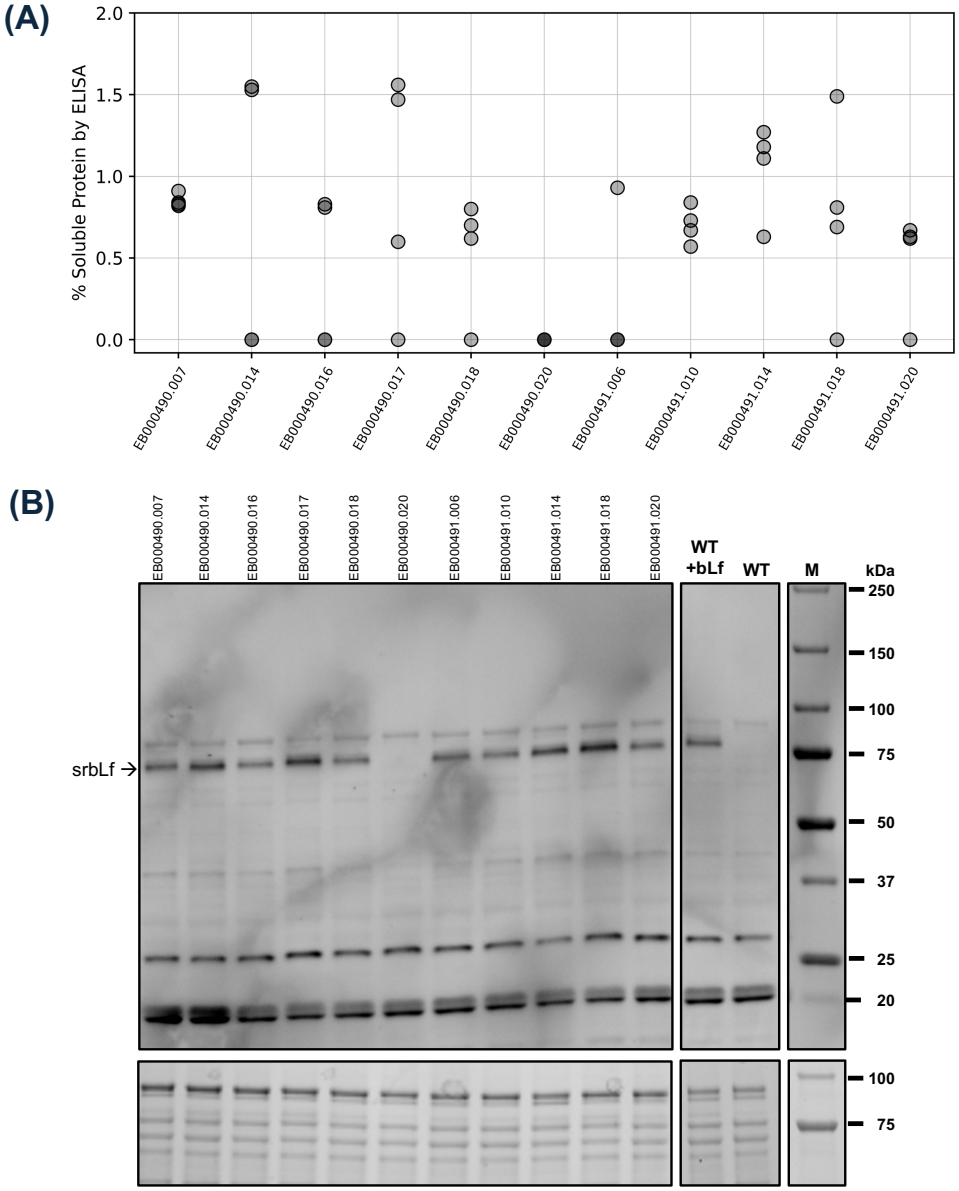
Expression of srbLf in T1 soybean seeds. **(A)** Four seeds from each of 11 independent single-copy (CNV = 1) T0 events were analyzed by ELISA. Each dot represents an individual T1 seed, and events are plotted along the x-axis. Expression values are reported as percent of total soluble protein (% soluble protein).**(B)** Upper panel, Western blot of seed protein extracts. Lanes 1– 11, extracts from recombinant soybean plants (EB labels); lane 12, wild-type extract spiked with commercially available lactoferrin (WT+bLf); lane 13, wild-type soybean seed extract (WT). Both commercial lactoferrin and srbLf were detected at an apparent molecular weight of ~80 kDa. Lower panel, loading control showing total protein by stain-free detection (Bio-Rad) on 4–20% TGX Criterion gels, centered on the 75 kDa region. A total of 2.5 µg of total soluble protein was loaded per lane.

As part of the workflow to confirm lactoferrin expression in seeds, Western blot analysis was used to validate the ELISA results and to verify the expected molecular weight (Figure 1B). For each of the 11 transgenic lines, the seed sample with the highest lactoferrin expression was selected, and protein extracts were subjected to SDS-PAGE followed by Western blotting. Transgenic plants showed a distinct lactoferrin band at ~80 kDa, similar to the standard lactoferrin spiked into a wild-type protein extract which showed no band otherwise. Non-specific antibody binding was observed to native soybean proteins at approximately 90, 30 and 20 kDa. Consistent with the ELISA results, no recombinant protein was detected for event EB000490.020.

### 3.3 T1 generation analysis of zygosity and segregation

To advance soybean lines with stable inheritance and high-level expression of bovine lactoferrin, three single-copy T0 events with the highest protein accumulation in T1 seeds were selected for propagation (EB000490.014, EB000490.017 and EB000491.018). From each line, approximately 24 seeds were planted, and leaf tissue was sampled from the germinated T1 plants for zygosity testing by ddPCR. CNV analysis was used to classify progeny into wild type (CNV = 0), hemizygous (CNV = 1), or homozygous (CNV = 2) categories. Segregation ratios were compared with the expected 1:2:1 Mendelian distribution predicted for selfed hemizygous parents. For all three lines, Chi-square tests yielded p-values *>* 0.05, indicating that observed segregation did not significantly deviate from the Mendelian expectation (Table 2). These results confirm that the T0 parents were truly hemizygous (CNV = 1) and that the lactoferrin expression cassette is stably transmitted to the next generation. Importantly, the inheritance patterns observed at the DNA level were consistent with protein expression data from T1 seeds, validating the strategy of combining expression screening with ddPCR-based zygosity testing to select lines for advancement.

**Table 2.** Segregation analysis of T1 progeny from three independent single-copy T0 events. Chi-square and p values are presented.

|  | **CNV value** |  |  |  |  |  |
| **Parent plant ID** | **0** | **1** | **2** | **Total** | *χ*<sup>2</sup> | **p value** |
|---|---|---|---|---|---|---|
| EB000490.014 | 7 | 11 | 6 | 24 | 0.25 | 0.88 |
| EB000490.017 | 4 | 16 | 3 | 23 | 3.6 | 0.17 |
| EB000491.018 | 4 | 13 | 7 | 24 | 0.92 | 0.63 |

CNV = copy number variation, as determined by ddPCR.

### 3.4 T2 seeds analysis

Following segregation analysis, all T1 CNV = 2 plants from each line were retained and grown to produce T2 seeds. These seeds were analyzed to confirm stability of lactoferrin expression. For all three lines, 100% of the tested T2 seeds expressed lactoferrin, confirming the CNV = 2 status of the parent plant. Mean expression levels, reported as a percentage of total soluble protein, were 1.5 ± 0.3%, 1.9 ± 0.1%, and 1.7 ± 0.4% for line EB000490.014, EB000490.017, and EB000491.018, respectively (Table 3).

**Table 3.** Lactoferrin expression levels in T2 seeds.

|  |  |  |  | **% soluble protein by ELISA** |  |  |  |
| **Parent plant ID** | **T1, CNV = 2, plant count** | **Seed generation** | **Seed count** | **Max** | **Min** | **Mean** | **SD** |
|---|---|---|---|---|---|---|---|
| EB000490.014 | 6 | T2 | 24 | 1.9 | 0.8 | 1.5 | 0.3 |
| EB000490.017 | 3 | T2 | 12 | 2.1 | 1.7 | 1.9 | 0.1 |
| EB000491.018 | 7 | T2 | 28 | 2.5 | 1.1 | 1.7 | 0.4 |

Between 12 and 28 seeds were analyzed per parental event. Expression levels were measured by ELISA and are reported as a percentage of total soluble protein, with maximum, minimum, and mean values presented.

Comparison of expression levels between T1 and T2 seeds confirmed that lactoferrin accumulation was maintained across generations and shifted upward, as expected for the transition from segregating T1 to homozygous T2 seeds, demonstrating stable inheritance of the transgene (Figure 2).

**Figure 2.**
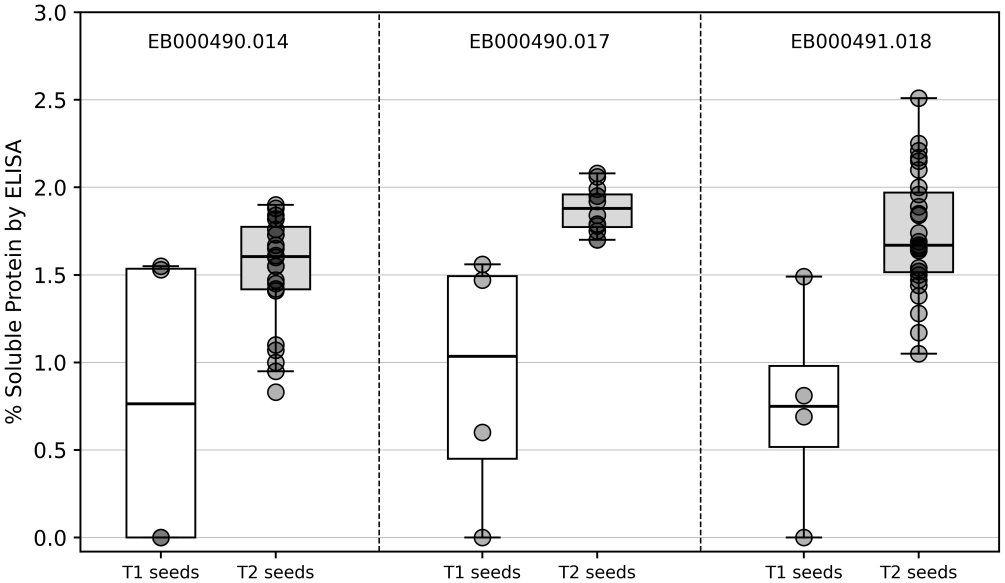
Comparison of lactoferrin expression levels in T1 and T2 seeds from three selected events. Expression levels were quantified by ELISA. Each data point represents an individual seed, and box plots show the distribution of expression within each event at either the T1 or T2 generation.

Since expression levels were comparable among lines, we decided to focus subsequent analyses on the parental event EB000490.014. In-depth molecular characterization of event EB000490.014 via next-generation sequencing (NGS) followed by PCR amplification and Sanger sequencing confirmed a single-copy T-DNA insertion within chromosome 14. Structural analysis of the integrated T-DNA cassette revealed no evidence of truncation, rearrangement, or vector backbone sequence outside the T-DNA borders, consistent with a precise and complete integration event. T-DNA integration was accompanied by a 41 bp deletion of the native genomic sequence, spanning positions 3,482,754 to 3,482,794 (Wm82.a4.v1) between Glyma.14G045700 and Glyma.14G045900 (Figure 3). All distances are reported from the T-DNA/genome junctions and exclude the 41 bp deleted segment. The insertion site is located 6,990 bp downstream of the 3^*′*^ terminus of Glyma.14G045700. With respect to the nearest downstream locus, Glyma.14G045900, the insertion is positioned 227 bp upstream of the 5^*′*^ untranslated region (UTR) and 434 bp upstream of the predicted translational start codon. Glyma.14G045900 encodes an HMG-CoA reductase-like protein. No differences in growth or seed phenotype were observed between EB000490.014 and wild type. The event was therefore advanced to the next generation and T3 seeds were bulked to enable lactoferrin production and subsequent protein characterization.

**Figure 3.**
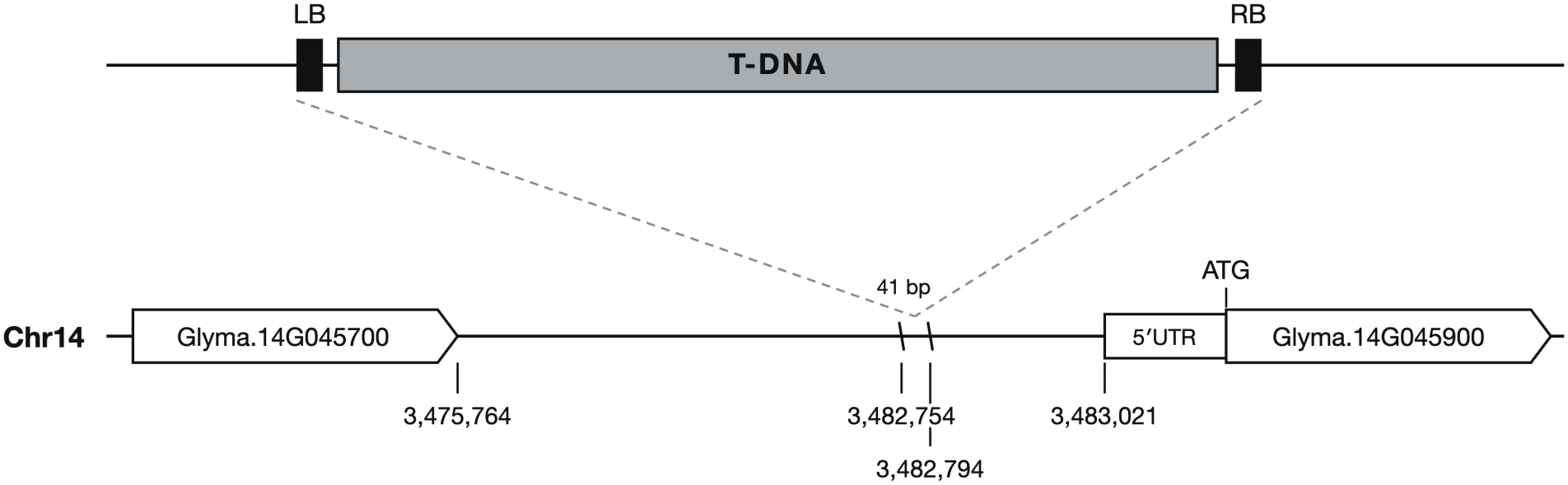
Genomic location of the T-DNA insertion on chromosome 14. Schematic of the single-copy T-DNA insertion in event EB000490.014, shown with its left (LB) and right (RB) borders above the corresponding region of chromosome 14. Integration was accompanied by a 41 bp deletion. Not to scale.

### 3.5 Purification and structural characterization of srbLf

Following T3 seed production, srbLf was extracted from mature soybeans harvested approximately 120 days after planting. Protein extraction was performed under native conditions to preserve lactoferrin’s structural integrity. The protein was then purified using ion exchange chromatography (Figure 4A), with srbLf-containing fractions identified through Western blot analysis using an anti-bLf antibody. Positive fractions were pooled and processed via tangential flow filtration (TFF) for buffer exchange, concentration and lyophilized for long term storage. Recovery of srbLf across the cation exchange chromatography step averaged 69.2 ± 7.0% across ten independent batches.

**Figure 4.**
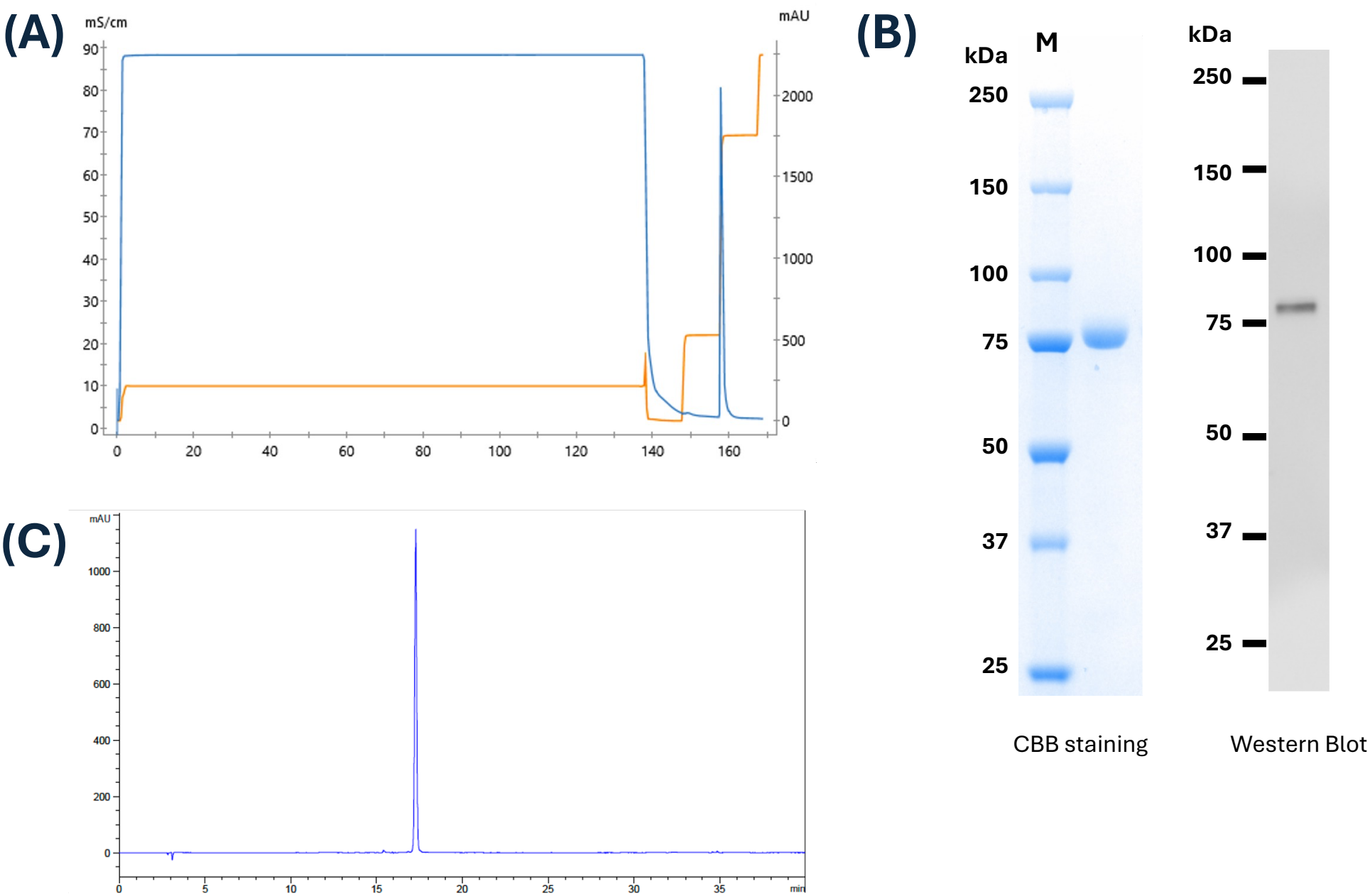
Purification and characterization of srbLf. **(A)** Purification chromatogram of srbLf. The blue trace represents absorbance at 280 nm (mAU), and the orange trace shows conductivity (mS/cm). **(B)** Analysis of purified srbLf by SDS-PAGE followed by Coomassie Brilliant Blue (CBB) staining (left) and Western blotting (right). The purified srbLf band migrated at approximately 80 kDa. **(C)** Analytical RP-HPLC chromatogram of purified srbLf.

SDS-PAGE and Western blot analyses showed that purified srbLf migrated as a single band at approximately 80 kDa, consistent with the expected molecular weight and comparable to native bovine lactoferrin (Figure 4B). Protein purity was evaluated by SDS-PAGE with Coomassie Brilliant Blue (CBB) staining and by reverse-phase high-performance liquid chromatography (RP-HPLC). No contaminating bands were detected by CBB staining, and RP-HPLC gave 96 ± 0.9% purity (across seven independent batches), with a single predominant peak corresponding to srbLf (Figure 4C).

For further characterization, purified srbLf was analyzed by high-resolution mass spectrometry. Two distinct molecular mass populations were detected across three independent srbLf preparations, with measured values of 81078 ± 0.6 and 82251 ± 1.5 Da (mean ± SD; Table 4). A single predominant population was detected for commercially sourced bLf (82,931 Da; Table 4). As lactoferrin is a glycoprotein containing multiple N-linked glycosylation sites (Zlatina and Galuska, 2021), the observed molecular masses of both srbLf and commercial bLf were greater than the theoretical values calculated from the amino acid sequence. The differences observed between srbLf and bLf are attributable to variations in the glycosylation machinery of the respective mammalian and plant expression systems. The repeated detection of nearly identical molecular masses across independently grown plants indicates that srbLf glycosylation is highly reproducible. The presence of two distinct srbLf populations likely reflects heterogeneity arising from the plant glycosylation system (Strasser, 2016). The two populations differ by 1,173 Da, close to the mass of a paucimannosidic plant N-glycan carrying three mannose, one xylose, one fucose, and two N-acetylglucosamine residues (Man_3_XylFucGlcNAc_2_, 1,171 Da), which would be consistent with differential occupancy of a single glycosylation site (Staudacher et al., 1999).

**Table 4.** Identified molecular masses of recombinant (srbLf) and commercial bovine lactoferrin (bLf) determined by high-resolution mass spectrometry.

| **Sample** |  | **Molecular mass (Da)** |
|---|---|---|
| srbLf | Batch 1 | 81078, 82252 |
|  | Batch 2 | 81079, 82253 |
|  | Batch 3 | 81078, 82250 |
| Native bLf, Lactoferrin Co. |  | 82931 |

For additional verification of protein identity and sequence integrity of the purified srbLf, N-terminal sequencing by Edman degradation and peptide mapping were performed. Edman degradation revealed the expected N-terminal sequence (APRKNV) for the first six residues (Figure 5, residues are underlined). The reliability for alanine at cycle 1 (81.9%) supports correct N-terminal processing and correct removal of the signal peptide.

**Figure 5.**
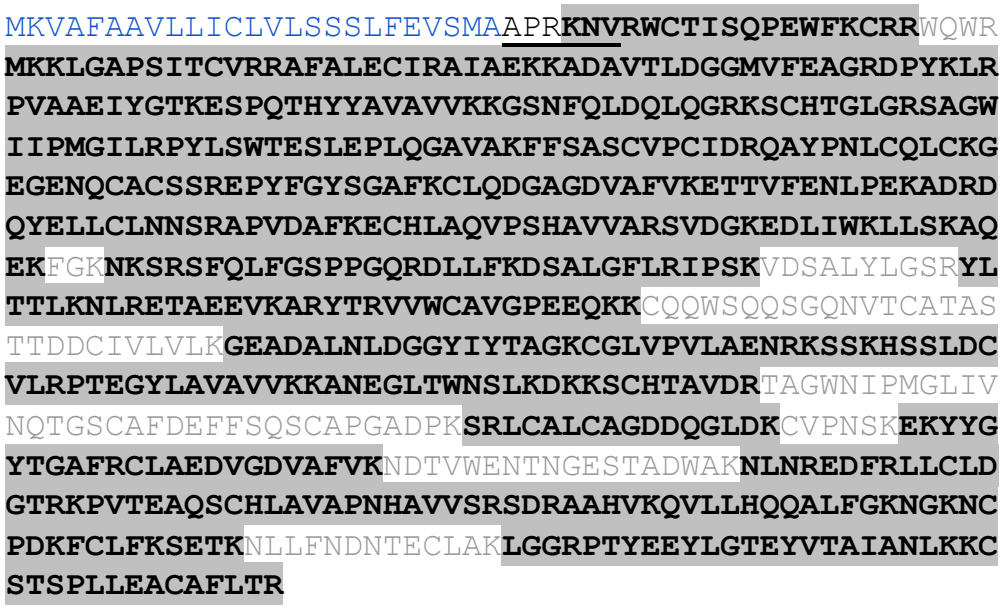
LC-MS/MS peptide mapping of srbLf. The signal peptide region, which is removed during protein processing, is indicated in blue. Amino acids identified by N-terminal Edman sequencing are underlined. Peptides identified by LC-MS/MS are in bold and highlighted in grey, resulting in an overall sequence coverage of 84%.

Peptide mapping analysis further confirmed the identity of the purified protein. LC-MS/MS analysis of tryptic peptides identified sequences corresponding to the expected amino acid sequence of srbLf. Overall, 111 peptides were detected, of which 108 were unique to srbLf, resulting in 9,984 peptide-spectrum matches (PSMs) and a cumulative peptide score of 1,096.714. Mapping of the identified peptides to the target protein sequence yielded 84% sequence coverage, with peptides spanning most of the protein, including the C-terminal region (Figure 5). Together with the N-terminal sequencing results, these data are consistent with the expected primary structure of the processed recombinant protein.

As mentioned above, the mass heterogeneity observed by intact mass analysis suggested post-translational modifications, most likely glycosylation. Indeed, bLf is known to be a highly glycosylated protein, and five potential N-glycosylation sites have been reported (Karav et al., 2017; Zlatina and Galuska, 2021). Although the precise biological functions of these glycans remain to be fully elucidated, with reported roles in proteolytic resistance and antimicrobial activity, glycosylation is an important feature of lactoferrin. The glycosylation status of srbLf was therefore examined using the Pierce™ Glycoprotein Staining Kit, which confirmed that srbLf was glycosylated (Figure 6, untreated srbLf).

**Figure 6.**
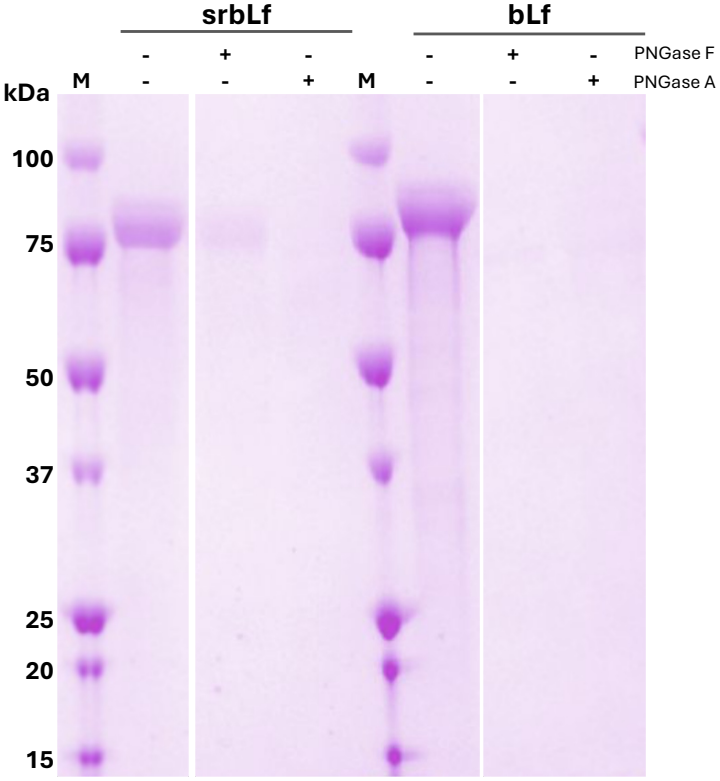
Glycosylation analysis of srbLf and bLf by periodic acid-Schiff (PAS) staining. Purified srbLf and commercial bLf were incubated without enzyme, with PNGase F, or with PNGase A, as indicated above each lane, and resolved by SDS-PAGE followed by PAS staining. M, molecular weight marker.

To further characterize the glycosylation pattern of srbLf, samples were treated with the deglycosylation enzyme PNGase F. PNGase F releases N-linked glycans by cleaving between the innermost GlcNAc and the asparagine residue, but it is blocked when the core GlcNAc carries an *α*(1,3)-linked fucose. Commercial bLf was completely deglycosylated following PNGase F treatment (Figure 6, bLf + PNGase F). In contrast, a faint glycoprotein signal was still detected for srbLf after PNGase F digestion (Figure 6, srbLf + PNGase F), indicating the presence of PNGase F-resistant N-glycans.

To test whether this resistance reflected *α*(1,3)-linked fucose, srbLf was subsequently treated with PNGase A, which cleaves the same bond but tolerates core *α*(1,3)-fucosylation (Tretter et al., 1991). No glycoprotein signal was detected after PNGase A treatment, indicating that srbLf carries PNGase F-resistant N-glycans consistent with *α*(1,3)-linked core fucosylation (Figure 6, srbLf + PNGase A). A comparable plant-type pattern was reported for recombinant human lactoferrin produced in rice, where the predominant glycans were small structures containing two to three mannose residues with core fucose and xylose, and lacking galactose and sialic acid (Nandi et al., 2005). These experiments do not identify which glycosylation sites carry these glycans, but the 1,173 Da difference between the two mass populations is consistent with variable occupancy at a single site.

### 3.6 Functional Characterization of srbLf

Following confirmation of the structural integrity and correct processing of srbLf, its functional properties were evaluated to determine whether the recombinant protein retained the key biological characteristics of native bovine lactoferrin.

#### 3.6.1 In vitro digestibility

The digestibility of purified srbLf was evaluated under simulated gastric conditions to determine whether its proteolytic profile was comparable to that of native bLf, supporting functional equivalence and the safety of srbLf.

Both srbLf and bLf were rapidly degraded upon the addition of pepsin (Figure 7). The intact ~80 kDa bands disappeared within 15–30 s, and both proteins were degraded into fragments smaller than 10 kDa by 30 min. Digestion kinetics were comparable between srbLf and bLf. These results indicate that srbLf undergoes proteolysis similar to that of bLf and is therefore expected to behave comparably in the human gastrointestinal tract.

**Figure 7.**
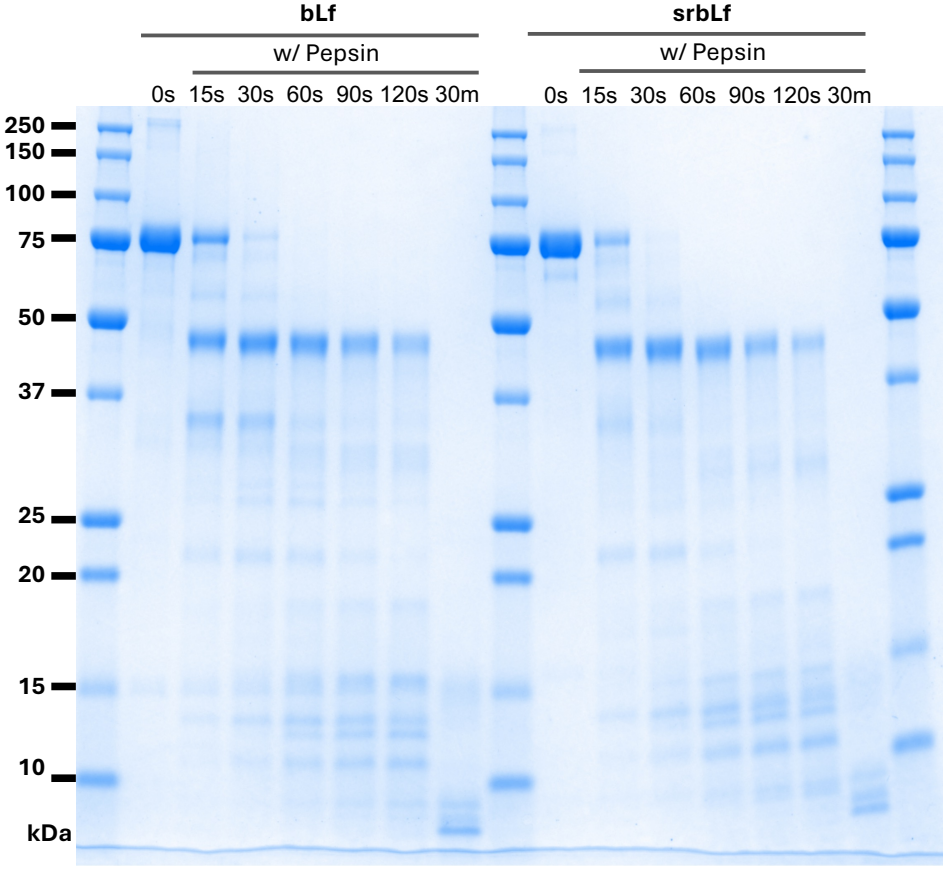
Pepsin digestibility of srbLf and bLf in simulated gastric fluid (SGF). The proteins were incubated with pepsin under SGF conditions, and aliquots were collected at the indicated time points to evaluate time-dependent degradation profiles by SDS-PAGE followed by CBB staining.

Consistent results were obtained at the higher enzyme-to-substrate ratio of 1 unit of pepsin per µg of protein. In the absence of pepsin, both srbLf and bLf remained intact throughout the 60 min incubation, confirming that degradation was enzyme-dependent (Supplementary Figure S1).

#### 3.6.2 Metal Analysis

Having established that srbLf displays a proteolytic profile similar to bLf, we next examined whether it retained another key biochemical property of lactoferrin, its ability to bind ferric ions. Lactoferrin’s iron-binding and transport capabilities are central to its biological function. Accordingly, the iron content of srbLf was quantified by inductively coupled plasma mass spectrometry (ICP-MS) (Table 5).

**Table 5.** Iron, manganese and zinc percent saturation of lactoferrin from different sources as determined by ICP-MS.

| **Name** | **n** | **% Fe saturation** | **% Mn saturation** | **% Zn saturation** |
|---|---|---|---|---|
| Native bLf, Lactoferrin Co. | 6 | 9.40 ± 0.75 | 0.03 ± 0.0001 | BQ |
| Analytical bLf, Supelco | 3 | 88.7 ± 1.2* | BQ | BQ |
| Native srbLf (Batch SB05716) | 9 | 83.7 ± 2.9 | 0.14 ± 0.030 | 0.12 ± 0.01 |
| Native srbLf (Batch SB07130-1) | 3 | 83.1 ± 6.3 | 0.15 ± 0.002 | BQ |
| Native srbLf (Batch SB07130-2) | 3 | 84.0 ± 0.8 | 0.10 ± 0.002 | BQ |

All proteins were >95% pure (srbLf by RP-HPLC; commercial preparations per supplier certificate of analysis). BQ = below limit of quantitation.
\*Certificate of analysis reported 91% for Fe saturation.

Metal analysis revealed that the iron saturation level of soybean-derived lactoferrin was 83–84% across three independently grown and processed greenhouse batches, comparable to that of analytical-grade bLf (Supelco), a preparation supplied iron-saturated as a reference standard, whereas the native commercial bLf showed an iron saturation level of 9.40 ± 0.75%. This finding aligns with previous reports showing that native bLf typically exhibits 10–20% iron saturation (Bokkhim et al., 2013; Wang et al., 2019). Thus, soybean-expressed lactoferrin contained substantially more iron than milk-derived bLf (Table 5). Similarly, rice-expressed rhLF was reported to contain 1.2 mg iron per gram of protein, corresponding to approximately 85% saturation (Nandi et al., 2005), and yeast-expressed lactoferrin has been reported at 50–60% (Lu et al., 2024). The higher iron content in srbLf may reflect the natural propensity of soybean seeds to accumulate iron, which could contribute to enhanced incorporation of ferric ions into the recombinant protein during expression.

Manganese and zinc, which can bind to lactoferrin, were also measured, but both were near or below the limit of quantitation in all samples (Table 5): manganese did not exceed 0.15% saturation in any srbLf batch, and zinc was quantifiable only in batch SB05716 (0.12 ± 0.01%), indicating negligible occupancy of the binding sites by these metals.

#### 3.6.3 Antimicrobial activity against Escherichia coli

In addition to its high ferric ion affinity, lactoferrin is well known for its antimicrobial properties (Gruden and Poklar Ulrih, 2021; Cao et al., 2022). To determine whether srbLf retained this function, antibacterial activity was assessed using a disc diffusion assay with *Escherichia coli* as the model organism. Because iron saturation modulates the antimicrobial activity of lactoferrin against *E. coli*, an apo form of srbLf was prepared by removing ferric ions under acidic conditions (see Materials and Methods).

The disc diffusion assay demonstrated that apo-srbLf displayed clear antibacterial activity comparable to that of native bLf, with inhibition zones of 15 mm and 16 mm, respectively (Table 6, representative experiment). In contrast, native srbLf and analytical-grade iron-enriched bLf produced no inhibition zone. Kanamycin, used as a positive control, produced an 18 mm inhibition zone, whereas water showed no activity. Absolute zone diameters varied between independent runs, but the same pattern was observed in three independent experiments.

**Table 6.** Antimicrobial activity against *Escherichia coli*.

| **Description** | **Total amount** | **Zone of inhibition** |
|---|---|---|
| Apo-srbLf | 2 mg | 15 mm |
| Native srbLf | 2 mg | No inhibition zone observed |
| Native bLf, Lactoferrin Co. | 2 mg | 16 mm |
| Analytical bLf, Supelco | 2 mg | No inhibition zone observed |
| Kanamycin | 10 µg | 18 mm |
| Water | – | No inhibition zone observed |

Values are from one representative experiment of three. Zones of inhibition include the 6-mm disc.

These findings demonstrate that apo-srbLf retains antibacterial activity against *E. coli* comparable to that of bovine lactoferrin, indicating that soybean expression preserves this functional property.

#### 3.6.4 Antimicrobial activity against a panel of foodborne pathogens

To extend this analysis beyond *E. coli*, a suspension kill test was performed against five foodborne pathogens, with native srbLf tested alongside three lots of commercial bovine lactoferrin, a bovine colostrum lactoferrin and two human milk lactoferrins (Table 7). Native srbLf reduced counts of *B. cereus* and *S. aureus* strongly and of *C. sakazakii* moderately, and showed no activity against *E. coli* or *K. pneumoniae*, reproducing the disc diffusion result for *E. coli* by an independent method. The three bovine lactoferrin lots (bLf-A, -B, -C) were active against all three Gram-negative organisms, consistent with the iron-dependent activity observed by disc diffusion. These lots gave identical scores for three of the five organisms and differed by one step for the other two, indicating acceptable reproducibility of the classification.

**Table 7.** Antimicrobial activity of lactoferrin preparations against five foodborne pathogens.

|  | **Gram-negative** |  |  | **Gram-positive** |  |
| **Description** | ***E. coli*** | ***K. pneumoniae*** | ***C. sakazakii*** | ***B. cereus*** | ***S. aureus*** |
|---|---|---|---|---|---|
| *Bovine lactoferrin* |  |  |  |  |  |
| Native bLf-A, Yili | + | + | ++ | + | − |
| Native bLf-B, Yili | ++ | ++ | ++ | + | − |
| Native bLf-C, Yili | + | + | ++ | + | − |
| bLf colostrum, Merck L4765 | − | − | − | − | − |
| *Human lactoferrin* |  |  |  |  |  |
| Holo hLf, Merck L3770 | − | − | − | + | − |
| hLf, Merck L4894 | − | − | + | + | − |
| *Soybean bovine lactoferrin* |  |  |  |  |  |
| Native srbLf | − | − | + | ++ | ++ |

Activity: −, none detected; +, some; ++, strong.

Together, the two antimicrobial assays resolve two components of srbLf activity. One is iron-dependent: inhibition of the Gram-negative organisms was largely confined to the apo form, as expected if iron sequestration is the operative mechanism. The other is not: the iron-saturated protein remained strongly active against the Gram-positive organisms, indicating a mechanism distinct from iron sequestration. Whether that mechanism is independent of iron was not resolved here.

#### 3.6.5 Thermal stability of as-produced lactoferrin

Expressing lactoferrin in soybean opens a route to plant-based foods that carry the protein directly, without a separate fortification step. Whether the lactoferrin is consumed in the seed matrix or purified and added to a formulation, it needs to survive thermal processing. To assess thermal stability, srbLf and bLf were heat-treated at the indicated temperatures for 30 s or 2 min and analyzed by heparin affinity chromatography, a method widely used for lactoferrin characterization in dairy and infant formula applications and the basis of AOAC-validated methods (Frueh et al., 2024). Both proteins were tested in their as-produced state, without adjustment of iron saturation. Peak area was used as a measure of correctly folded lactoferrin remaining after heat treatment, and values are reported as mean ± SD from three independent replicates (Table 8, Supplementary Figure S2).

**Table 8.** Effect of temperature and heating time on native srbLf and native bLf.

|  | **30 s** |  | **2 min** |  |
| **% area of peak** | **srbLf** | **bLf** | **srbLf** | **bLf** |
|---|---|---|---|---|
| RT | 100.0 ± 0.0 | 100.0 ± 0.0 | 100.0 ± 0.0 | 100.0 ± 0.0 |
| 63 °C | 96.0 ± 1.5 | 97.7 ± 4.5 | 93.2 ± 3.8 | 101.2 ± 8.9 |
| 72 °C | 95.7 ± 0.4 | 99.9 ± 3.8 | 67.8 ± 4.8 | 65.8 ± 10.7 |
| 80 °C | 93.6 ± 1.7 | 94.9 ± 1.4 | 37.6 ± 2.7 | 20.4 ± 10.4 |
| 89 °C | 79.7* ± 0.8 | 60.4 ± 4.8 | 2.9 ± 1.4 | 7.5 ± 5.4 |

Values are expressed as percentage of the RT peak area for each protein.
Data are reported as mean ± SD from three independent replicates.
\*p < 0.05 for the comparison between srbLf and bLf at the same temperature and heating time (Welch's t-test).

At room temperature, peak area was defined as 100% for both srbLf and bLf. Both proteins retained *>*93% peak area following treatment at 63 °C and after 30 s at 72–80 °C. More extensive heating reduced heparin-binding activity in both proteins; at 89 °C for 30 s, srbLf retained higher activity than bLf (79.7 ± 0.8% vs. 60.4 ± 4.8%), whereas both proteins lost nearly all activity after 2 min. Two-way ANOVA followed by Welch’s t-tests identified a significant difference between proteins at 89 °C after 30 s (p = 0.021); no significant pairwise differences were observed at other temperatures or after 2 min of heating (Supplementary File 1). Because native srbLf is substantially more iron-saturated than native bLf (Table 5), and iron saturation increases the thermal stability of lactoferrin (Bokkhim et al., 2013), this difference likely reflects the higher iron loading of srbLf rather than an intrinsic property of the recombinant protein.

To test this hypothesis, apo-srbLf was subjected to the same heat treatment (Supplementary File 2). Apo-srbLf lost heparin binding substantially faster than native srbLf, retaining 48.3 ± 5.7% at 80 °C for 30 s compared with 93.6 ± 1.7% for native srbLf, confirming that iron saturation contributes to the thermal stability of srbLf (n = 3).

To summarize, as produced, srbLf was at least as heat-stable as commercial bLf across the temperature range, retaining higher binding at 89 °C for 30 s, an effect attributable to its iron loading. srbLf may therefore tolerate a wider range of thermal processing conditions, which would provide flexibility when setting pasteurization parameters for applications such as soymilk.

### 3.7 Illustrative sustainability model

Demand for lactoferrin is projected to continue rising, and additional supply must come from somewhere. To place srbLf production in the context of conventional dairy sourcing, we estimated the water, land, and greenhouse gas footprints associated with producing 1 kg of lactoferrin from each system as the sole objective of production, that is, the resources required if cows or soybeans were bred or grown for lactoferrin alone (Table 9). Estimates were derived from published crop and milk production footprints (Mekonnen and Hoekstra, 2012; Mekonnen and Hoekstra, 2013; Poore and Nemecek, 2018; Cavallito et al., 2026) and calculated across a range of seed expression levels, assuming a dairy lactoferrin concentration of 0.1 g/L (Dyrda-Terniuk and Pomastowski, 2023). For both systems, the full footprint of the raw material was attributed to lactoferrin, without allocation to co-products.

**Table 9.** Illustrative environmental footprint of producing 1 kg of lactoferrin.

|  |  | **Cow** | **Soybeans, % soluble protein (illustrative)** |  |  | **Reduction factor** |
|  | **Units** | **0.1 g/L** | **1%** | **5%** | **8%** |  |
|---|---|---|---|---|---|---|
| Total water footprint | m<sup>3</sup> | 10,000 | 400 | 80 | 50 | 25 to 200× |
| Land use | m<sup>2</sup>·year | 89,000 | 725 | 145 | 90 | 120 to 1000× |
| Greenhouse gas emissions | kg CO<sub>2</sub>eq | 32,000 | 250 | 50 | 31 | 130 to 1000× |

These values represent theoretical minimums based on expression level and upstream crop/milk footprints. For both systems, the entire footprint of the raw material (milk or soybean) was allocated to lactoferrin, without accounting for co-products such as other milk or soy proteins, oil, or meal. Downstream processing steps were excluded.

At a conservative expression level of 1% of total soluble protein, soybean-derived lactoferrin required an estimated 400 m^3^ of water, 725 m^2^·year of land, and generated 250 kg CO_2_eq per kg of product, compared with 10,000 m^3^, 89,000 m^2^·year, and 32,000 kg CO_2_eq for dairy-derived lactoferrin. This corresponds to reductions of approximately 25-, 120-, and 130-fold, respectively. At higher expression levels of 5% and 8% of total soluble protein, the modeled reductions rise to as much as 200-, 1000-, and 1000-fold. These values represent theoretical minimums based on expression level and upstream crop or milk footprints; downstream processing is excluded.

## 4 Discussion/Conclusion

In this study, we demonstrate that stable, regulatory-compliant soybean plants can produce recombinant bovine lactoferrin (srbLf) with biochemical and functional properties comparable to conventional bovine-derived lactoferrin. Detailed characterization confirmed the expected primary structure, correct signal peptide processing, and plant-type N-glycosylation. The recombinant protein showed comparable digestibility in simulated gastric fluid, efficient iron binding, and antimicrobial activity, indicating that the difference in glycosylation does not compromise these functions. The significance of this work is that bovine lactoferrin produced in soybean performs like the animal-derived protein while enabling a fundamentally different route to scale and commercialization.

Global demand and supply for lactoferrin have risen substantially, from approximately 80 metric tons annually in 2006 to 300 metric tons in 2021 and is projected to reach 580 metric tons by 2030. This increase is driven by its expanding use in infant nutrition, nutraceuticals, and skincare, whereas dairy-based supply remains limited by the low abundance of lactoferrin in bovine milk (Mao et al., 2023; Data Bridge Market, 2024; Straits, 2025). Although bovine lactoferrin production has increased, dairy alone is unlikely to provide a sufficient long-term solution as demand continues to grow (Dyrda-Terniuk and Pomastowski, 2023; Mao et al., 2023). In this context, the main advantage of plant molecular farming is expansion via agriculture rather than dependence on capital-intensive fermentation infrastructure.

Compared with microbial systems, plant-based production follows a different model. Precision fermentation can achieve high titers, but large-scale production depends on specialized facilities, tightly controlled process conditions, and, in some cases, methanol induction strategies that increase operational complexity and introduce regulatory and safety considerations (Lu et al., 2024; Skoog et al., 2025). In contrast, soybean-based production can leverage existing agricultural land, seed multiplication systems, and crop handling infrastructure. Once a high-performing event has been identified and fully characterized, scale-up can proceed through seed increase rather than facility expansion. After characterization of a lead event, homozygous single-insertion seeds can enter the multiplication pipeline, enabling kilogram-scale seed production within approximately 15 months. Seed production can be expanded to acre-scale pilot fields within approximately 20 to 22 months, without major investment in dedicated biomanufacturing infrastructure. Thus, unlike fermentation, where increased output requires additional bioreactor capacity, seed-based production can expand across successive generations. Additionally, soybeans are already cultivated globally at large scale, primarily to supply animal feed, so this model builds on existing agricultural systems rather than requiring new infrastructure. Scaling through agriculture does, however, require systems that preserve identity, ensure containment, and meet regulatory expectations. Closed-loop, identity-preserved production is well suited to this, supporting traceability and compliance while remaining compatible with existing agricultural workflows (Bresnahan et al., 2025).

One of the perceived limitations of plant systems is the complexity of downstream purification from crude plant extracts. However, this challenge is highly protein dependent. Lactoferrin is particularly well suited for soybean expression since its high isoelectric point and charge characteristics enabled its efficient purification and recovery from soybean seed extracts using a simple chromatographic workflow. Hence, the typical downstream processing challenges associated with plant-made proteins does not apply to this target. Expression level is the other determinant of practicality. In this study, our first-generation events accumulated srbLf to mean levels of 1.5–1.9% of total soluble protein (TSP), a level that supports practical production at manufacturing scale. Using different genetic strategies, we have since identified early events exceeding 8% of TSP, consistent with levels reported for other recombinant proteins in seed systems (Huang and Yang, 2005). This seed-based production strategy also provides flexibility in how srbLf can be used downstream. The protein can be recovered and purified as a standalone ingredient or retained within the seed matrix and carried into soy-based foods such as soymilk or yogurt.

We developed an illustrative model suggesting that this platform may offer substantial environmental advantages over conventional production systems (Table 9; (Mekonnen and Hoekstra, 2012; Mekonnen and Hoekstra, 2013; Poore and Nemecek, 2018; Cavallito et al., 2026)). Compared with dairy-derived lactoferrin, soybean-based production could markedly reduce water use, land use, and greenhouse gas emissions per kilogram of product, particularly as recombinant protein accumulation in seed increases. Although these estimates are preliminary and should be refined through full life-cycle and techno-economic analyses, they highlight a broader advantage of this approach: some high-value proteins may be produced more efficiently through agriculture than through animal supply chains. This is especially relevant as global food and protein systems face growing pressure from population growth, resource constraints, and the rising cost of animal-derived ingredients.

While these results are promising, several questions remain to be addressed in future work. The material characterized in the present study was derived from greenhouse-cultivated plants, and field-grown material will need to be tested. Regarding glycosylation, the structures of the individual N-glycans and their site occupancy remain to be characterized in detail. Finally, the environmental impact comparison presented here serves as an illustrative model and excludes co-product allocation and downstream processing operations. Taken together, our findings support soybean molecular farming as a practical platform for lactoferrin production and a potentially more sustainable path to scale.

## Author statement

AI-assisted tools were used for copyediting (grammar, syntax, and flow) and to prepare schematic figures. No AI tool was used to generate scientific ideas, results, interpretations, or conclusions.

## Data availability statement

All data supporting the conclusions of this study are included in the article and its supplementary material, with the exception of the transgene construct sequence and whole-genome sequencing reads, which are not publicly available as they contain proprietary information. Requests to access these should be directed to the corresponding author.

## Author contributions

**Viviane Lanquar (VL):** Writing – original draft; Writing – review & editing; Conceptualization; Supervision; Validation; Methodology; Visualization; Formal analysis. **Michi Izumi-Willcoxon (MIW):** Writing – original draft; Supervision; Validation; Methodology; Visualization; Formal analysis. **Steven Gruver (SG):** Investigation; Methodology. **Ryan Pace (RP):** Investigation. **Daniel Caddell (DC):** Investigation; Supervision; Validation; Methodology; Writing – review & editing. **Mandy Chan (MC):** Investigation; Supervision; Validation; Methodology; Writing – review & editing. **Leyla Hathwaik (LH):** Investigation; Supervision; Validation; Methodology; Writing – review & editing. **Camilla Herold (CH):** Investigation; Supervision; Validation; Methodology; Writing – review & editing. **Yanming Luo (YL):** Investigation; Methodology. **Tai Minh (TM):** Investigation; Methodology. **Minh Nguyen (MN):** Investigation. **Yaxin Wang (YW):** Investigation; Supervision; Validation; Methodology; Writing – review & editing. **Yuanyi Wang (YYW):** Investigation. **Emilie Xie (EX):** Investigation. **Chris Bruining (CB):** Investigation. **Pauline van Leusden (PvL):** Investigation; Methodology. **Matthias D. Eisner (MDE):** Supervision; Resources; Writing – review & editing. **Magi El-Richani (MR):** Funding acquisition; Conceptualization.

## Acknowledgements

We thank the Protein Facility of the Iowa State University Office of Biotechnology for intact mass analysis, Edman sequencing and protein identification; Dr Sarah Jantzi (Plasma Chemistry Laboratory, Center for Applied Isotope Studies, University of Georgia) for metals analysis; and Diego Wengier for critical review of the manuscript.

## Supplementary material

Supplementary Figures S1 and S2 are shown below. Supplementary File 1 (full statistical output for the heparin-binding analysis) and Supplementary File 2 (heat treatment of apo-srbLf) accompany the article.

## Supplementary figures

**Supplementary Figure S1.**
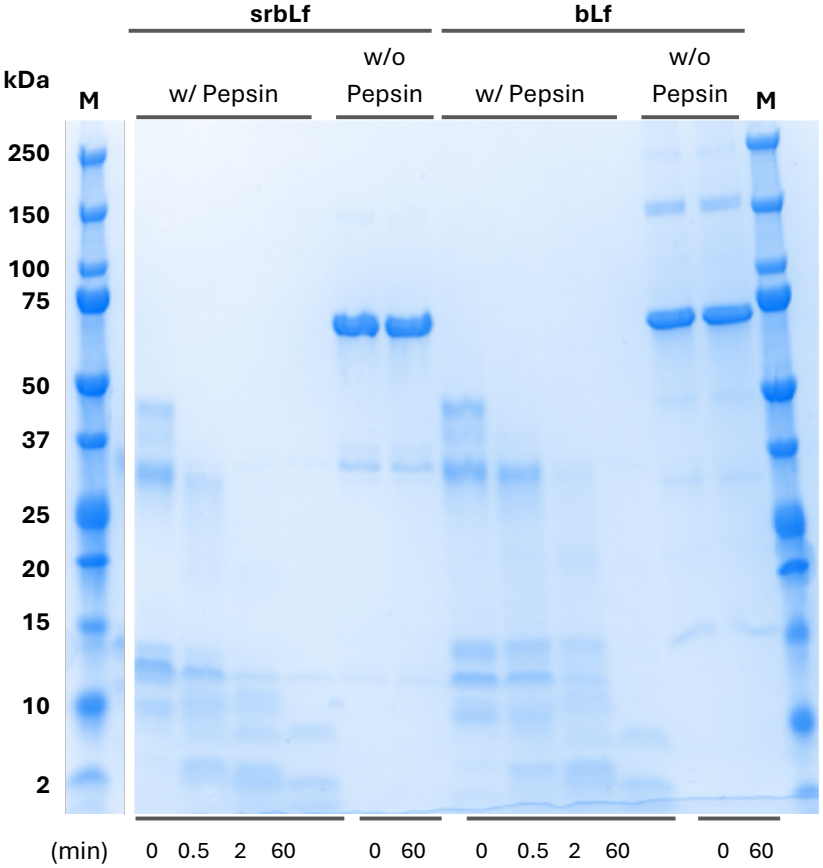
Pepsin digestibility of srbLf and bLf at the higher enzyme-to-substrate ratio. Proteins were incubated with pepsin at 1 unit per µg of protein, and aliquots were collected at 0, 0.5, 2, and 60 min to evaluate time-dependent degradation by SDS-PAGE followed by CBB staining. Both proteins were progressively digested, and by 60 min the intact ~80 kDa forms were fully degraded into fragments smaller than 10 kDa. The srbLf and bLf bands migrated slightly faster than in Figure 7, likely reflecting incomplete reduction during sample preparation, consistent with the 16 to 17 disulfide bonds present in lactoferrin

**Supplementary Figure S2.**
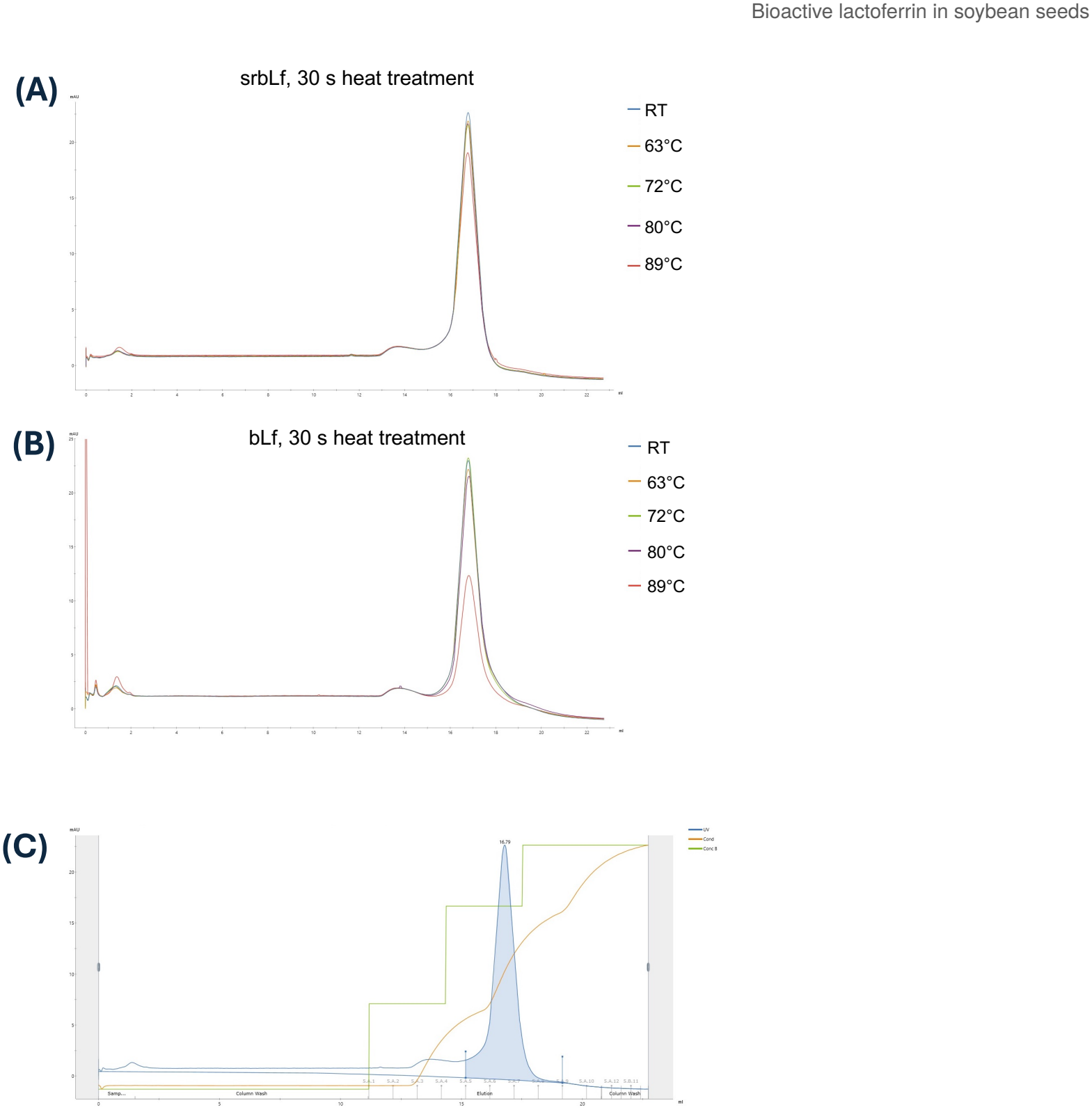
Heparin affinity chromatograms of srbLf (A) and bLf (B) after 30 s heat treatment at the indicated temperatures (RT, 63, 72, 80 and 89 °C). Data are from one representative experiment. (C) Example of peak area quantification using Unicorn software.

## References

Aragão, F.J.L., Sarokin, L., Vianna, G.R., and Rech, E.L. (2000). Selection of transgenic meristematic cells utilizing a herbicidal molecule results in the recovery of fertile transgenic soybean [Glycine max (L.) Merril] plants at a high frequency. Theoretical and Applied Genetics 101(1), 1–6. doi: 10.1007/s001220051441.

Baker, H.M., and Baker, E.N. (2012). A structural perspective on lactoferrin function. Biochem Cell Biol 90(3), 320–328. doi: 10.1139/o11-071.

Barros, C.A., Sanches, D., Marques de Carvalho, C.A., Santos, R.A., Ferraz de Souza, T.L., Macena Leite, V.L., et al. (2021). Influence of iron binding in the structural stability and cellular internalization of bovine lactoferrin. Heliyon 7(9), e08087. doi: 10.1016/j.heliyon.2021.e08087.

Bokkhim, H., Bansal, N., Grondahl, L., and Bhandari, B. (2013). Physico-chemical properties of different forms of bovine lactoferrin. Food Chem 141(3), 3007–3013. doi: 10.1016/j.foodchem.2013.05.139.

Bresnahan, K.A., Ferber, J.M., Carrato, J.T., Stoddard, T.J., Palad, P.V., and Richani, M. (2025). Closed-loop systems for plants expressing animal proteins: a modernized framework to safeguard the future of agricultural innovation. Front Plant Sci 16, 1426290. doi: 10.3389/fpls.2025.1426290.

Brodkorb, A., Egger, L., Alminger, M., Alvito, P., Assuncao, R., Ballance, S., et al. (2019). INFOGEST static in vitro simulation of gastrointestinal food digestion. Nat Protoc 14(4), 991–1014. doi:10.1038/s41596-018-0119-1.

Buziashvili, A., and Yemets, A. (2023). Lactoferrin and its role in biotechnological strategies for plant defense against pathogens. Transgenic Res 32(1-2), 1–16. doi: 10.1007/s11248-022-00331-9.

Cao, X., Ren, Y., Lu, Q., Wang, K., Wu, Y., Wang, Y., et al. (2022). Lactoferrin: A glycoprotein that plays an active role in human health. Front Nutr 9, 1018336. doi: 10.3389/fnut.2022.1018336.

Cavallito, A., Bianchi, I., Mancia, T., Catania, D., Rossi, M., and Marchetti, B. (2026). Evaluating the sustainability and productivity of conventional, organic, and regenerative agriculture in maize-soybean rotations: a modelling LCA study. Sci Rep 16(1). doi: 10.1038/s41598-026-38291-3.

Chong, D.K., and Langridge, W.H. (2000). Expression of full-length bioactive antimicrobial human lactoferrin in potato plants. Transgenic Research 9(1), 71–78. doi: 10.1023/A:1008977630179.

Data Bridge Market, R. (2024). “Global lactoferrin market – Size, share, and trends analysis report – Industry overview and forecast to 2032”.

Demir, R., Saritas, S., Bechelany, M., and Karav, S. (2025). Lactoferrin: Properties and Potential Uses in the Food Industry. Int J Mol Sci 26(4). doi: 10.3390/ijms26041404.

Dyrda-Terniuk, T., and Pomastowski, P. (2023). The Multifaceted Roles of Bovine Lactoferrin: Molecular Structure, Isolation Methods, Analytical Characteristics, and Biological Properties. J Agric Food Chem 71(51), 20500–20531. doi: 10.1021/acs.jafc.3c06887.

El-Richani, M., Lanquar, V., Klemaszewski, J., Wang, Y., Park, S., Cain, A., et al. (2024). Increased yield of milk protein per acre. United States patent application 18/598,187.

FAO (2024). “FAOSTAT: Crops and livestock products”. (Rome: Food and Agriculture Organization of the United Nations).

Figueroa-Lozano, S., Valk-Weeber, R.L., van Leeuwen, S.S., Dijkhuizen, L., and de Vos, P. (2018). Dietary N-Glycans from Bovine Lactoferrin and TLR Modulation. Mol Nutr Food Res 62(2). doi: 10.1002/mnfr.201700389.

Frueh, J.L., Shu, P., Vennard, T.R., Gray, M.A., and Phillips, S.C. (2024). Determination of bovine lactoferrin in powdered infant formula and adult nutritionals by heparin affinity extraction and reverse-phase high-performance liquid chromatography/ultraviolet detection (HPLC/UV): Single-laboratory validation, First Action 2021.10. Journal of AOAC International 107(4), 693–703. doi: 10.1093/jaoacint/qsae038.

Gonzalez-Chavez, S.A., Arevalo-Gallegos, S., and Rascon-Cruz, Q. (2009). Lactoferrin: structure, function and applications. Int J Antimicrob Agents 33(4), 301. doi: 10.1016/j.ijantimicag.2008.07.020.

Gruden, S., and Poklar Ulrih, N. (2021). Diverse Mechanisms of Antimicrobial Activities of Lactoferrins, Lactoferricins, and Other Lactoferrin-Derived Peptides. Int J Mol Sci 22(20). doi: 10.3390/ijms222011264.

Han, J., Lakshman, D.K., Galvez, L.C., Mitra, S., Baenziger, P.S., and Mitra, A. (2012). Transgenic expression of lactoferrin imparts enhanced resistance to head blight of wheat caused by Fusarium graminearum. BMC Plant Biol 12, 33. doi: 10.1186/1471-2229-12-33.

Herman, E.M., and Schmidt, M.A. (2015). “Towards Using Biotechnology to Modify Soybean Seeds as Protein Bioreactors,” in Recent Advancements in Gene Expression and Enabling Technologies in Crop Plants, 193–212.

Huang, N., and Yang, D. (2005). “ExpressTec: high level expression of biopharmaceuticals in cereal grains,” in Modern Biopharmaceuticals: Design, Development and Optimization, ed. J. Knäblein. (Weinheim, Germany: Wiley-VCH), 931–947.

Hughes, A.L., and Friedman, R. (2014). Evolutionary diversification of the vertebrate transferrin multi-gene family. Immunogenetics 66(11), 651–661. doi: 10.1007/s00251-014-0798-x.

Kaczmarek, K.A., Kosewski, G., Dobrzyńska, M., and Drzymała-Czyż, S. (2025). Lactoferrin Production: A Systematic Review of the Latest Analytical Methods. Applied Sciences 15(8). doi: 10.3390/app15084540.

Karav, S., German, J.B., Rouquie, C., Le Parc, A., and Barile, D. (2017). Studying Lactoferrin NGlycosylation. Int J Mol Sci 18(4). doi: 10.3390/ijms18040870.

Kim, J.W., Lee, J.S., Choi, Y.J., and Kim, C. (2025). The Multifaceted Functions of Lactoferrin in Antimicrobial Defense and Inflammation. Biomolecules 15(8). doi: 10.3390/biom15081174.

Kowalczyk, P., Kaczynska, K., Kleczkowska, P., Bukowska-Osko, I., Kramkowski, K., and Sulejczak, D. (2022). The Lactoferrin Phenomenon – A Miracle Molecule. Molecules 27(9). doi: 10.3390/molecules27092941.

Krolitzki, E., Schwaminger, S.P., Pagel, M., Ostertag, F., Hinrichs, J., and Berensmeier, S. (2022). Current practices with commercial scale bovine lactoferrin production and alternative approaches. International Dairy Journal 126. doi: 10.1016/j.idairyj.2021.105263.

Lambert, L.A., Perri, H., Halbrooks, P.J., and Mason, A.B. (2005). Evolution of the transferrin family: conservation of residues associated with iron and anion binding. Comp Biochem Physiol B Biochem Mol Biol 142(2), 129–141. doi: 10.1016/j.cbpb.2005.07.007.

Lanquar, V., and El-Richani, M. (2023). Recombinant fusion proteins for producing milk proteins in plants. United States patent application 17/851,624. 2023/06/27.

Lanquar, V., Hathwaik, L., and Wang, Y. (2024). Compositions and methods for expressing genes of interest in host cells. United States patent application 18/519,995. 2024/11/19.

Lee, J., Lee, S.K., Park, J.S., and Lee, K.R. (2023). Plant-made pharmaceuticals: exploring studies for the production of recombinant protein in plants and assessing challenges ahead. Plant Biotechnol Rep 17(1), 53–65. doi: 10.1007/s11816-023-00821-0.

Leman, A., Costa, S., Bess, A., Gale, J., Silvester, D., and Rodrigues, S. (2023). “Manufacturing capacity landscape and scaling strategies for fermentation-derived protein”. The Good Food Institute.

Lu, X., Cummings, C., Osuala, U.A., Yennawar, N.H., Namitz, K.E.W., Hellner, B., et al. (2024). Characterization of recombinant human lactoferrin expressed in Komagataella phaffii. Analyst 149(13), 3636–3650. doi: 10.1039/d4an00333k.

Mao, R., Ma, X., Hao, Y., Pen, G., Zheng, X., Yang, N., et al. (2023). Perspective: A proposal on solutions of modern supply chain construction for lactoferrin. J Dairy Sci 106(11), 7329–7335. doi: 10.3168/jds.2023-23328.

Mekonnen, M.M., and Hoekstra, A.Y. (2012). A Global Assessment of the Water Footprint of Farm Animal Products. Ecosystems 15(3), 401–415. doi: 10.1007/s10021-011-9517-8.

Mekonnen, M.M., and Hoekstra, A.Y. (2013). “Water footprint benchmarks for crop production”, in: Value of Water Research Report Series No. 64. (Delft, the Netherlands: UNESCO-IHE Institute for Water Education).

Mitra, A., and Zhang, Z. (1994). Expression of a human lactoferrin cDNA in tobacco cells produces antibacterial protein(s). Plant Physiology 106(3), 977–981. doi: 10.1104/pp.106.3.977.

Miura, K., Nagai, Y., Yokouchi, A., and Miwa, K. (2023). Expressing recombinant human lactoferrin with antibacterial activity in Nicotiana benthamiana. Plant Biotechnol (Tokyo) 40(1), 63–69. doi: 10.5511/plantbiotechnology.23.0128a.

Mohd-Padil, H., Mohd-Adnan, A., and Gabaldon, T. (2013). Phylogenetic analyses uncover a novel clade of transferrin in nonmammalian vertebrates. Mol Biol Evol 30(4), 894–905. doi: 10.1093/molbev/mss325.

Moore, S.A., Anderson, B.F., Groom, C.R., Haridas, M., and Baker, E.N. (1997). Three-dimensional structure of diferric bovine lactoferrin at 2.8 Å resolution. Journal of Molecular Biology 274(2), 222–236. doi: 10.1006/jmbi.1997.1386.

Nandi, S., Suzuki, Y.A., Huang, J., Yalda, D., Pham, P., Wu, L., et al. (2002). Expression of human lactoferrin in transgenic rice grains for the application in infant formula. Plant Science 163(4), 713–722. doi: 10.1016/S0168-9452(02)00165-6.

Nandi, S., Yalda, D., Lu, S., Nikolov, Z., Misaki, R., Fujiyama, K., et al. (2005). Process development and economic evaluation of recombinant human lactoferrin expressed in rice grain. Transgenic Res 14(3), 237–249. doi: 10.1007/s11248-004-8120-6.

O’Flaherty, R., Bergin, A., Flampouri, E., Mota, L.M., Obaidi, I., Quigley, A., et al. (2020). Mammalian cell culture for production of recombinant proteins: A review of the critical steps in their biomanufacturing. Biotechnol Adv 43, 107552. doi: 10.1016/j.biotechadv.2020.107552.

Poore, J., and Nemecek, T. (2018). Reducing food’s environmental impacts through producers and consumers. Science 360(6392), 987–992. doi: 10.1126/science.aaq0216.

Rech, E.L., Vianna, G.R., and Aragao, F.J. (2008). High-efficiency transformation by biolistics of soybean, common bean and cotton transgenic plants. Nat Protoc 3(3), 410–418. doi: 10.1038/nprot.2008.9.

Rizzi, M., Manzoni, P., Germano, C., Quevedo, M.F., and Sainaghi, P.P. (2025). Lactoferrin, a Natural Protein with Multiple Functions in Health and Disease. Nutrients 17(21). doi: 10.3390/nu17213403.

Rosa, L., Ianiro, G., and Cutone, A. (2025). Special Issue “New Insights into Lactoferrin”. Int J Mol Sci 26(20). doi: 10.3390/ijms26209891.

Salmon, V., Legrand, D., Slomianny, M.C., El Yazidi, I., Spik, G., Gruber, V., et al. (1998). Production of human lactoferrin in transgenic tobacco plants. Protein Expression and Purification 13(1), 127–135. doi: 10.1006/prep.1998.0886.

Samyn-Petit, B., Wajda Dubos, J.P., Chirat, F., Coddeville, B., Demaizieres, G., Farrer, S., et al. (2003). Comparative analysis of the site-specific N-glycosylation of human lactoferrin produced in maize and tobacco plants. Eur J Biochem 270(15), 3235–3242. doi:10.1046/j.1432-1033.2003.03706.x.

Sathasivan, K., Haughn, G.W., and Murai, N. (1991). Molecular basis of imidazolinone herbicide resistance in Arabidopsis thaliana var Columbia. Plant Physiology 97(3), 1044–1050. doi: 10.1104/pp.97.3.1044.

Schutz, A., Bernhard, F., Berrow, N., Buyel, J.F., Ferreira-da-Silva, F., Haustraete, J., et al. (2023). A concise guide to choosing suitable gene expression systems for recombinant protein production. STAR Protoc 4(4), 102572. doi: 10.1016/j.xpro.2023.102572.

Serban, S., Wang, J., Jia, H., Zhao, Y., Li, Y., Kou, X., et al. (2025). Strategies for the Chromatographic Purification of Lactoferrin from Dairy Sources and Fermentation Broth. Industrial Biotechnology 21(4), 255–263. doi: 10.1089/ind.2025.0035.

Skoog, E., Castagna, V., Omer, S., Madigan, J., Flagg, V., Burrick, K., et al. (2025). Structure and function of fermentation-derived bovine lactoferrin produced from Komagataella phaffii. Biochem Cell Biol 103, 1–17. doi: 10.1139/bcb-2024-0105.

Sreedhara, A., Flengsrud, R., Langsrud, T., Kaul, P., Prakash, V., and Vegarud, G.E. (2010). Structural characteristic, pH and thermal stabilities of apo and holo forms of caprine and bovine lactoferrins. Biometals 23(6), 1159–1170. doi: 10.1007/s10534-010-9366-5.

Staudacher, E., Altmann, F., Wilson, I.B.H., and März, L. (1999). Fucose in N-glycans: from plant to man. Biochimica et Biophysica Acta (BBA) – General Subjects 1473(1), 216–236. doi: 10.1016/S0304-4165(99)00181-6.

Straits, R. (2025). “Lactoferrin market size, share, growth, forecast 2025-2033”.

Strasser, R. (2016). Plant protein glycosylation. Glycobiology 26(9), 926–939. doi: 10.1093/glycob/cww023.

Suzuki, Y.A., Kelleher, S.L., Yalda, D., Wu, L., Huang, J., Huang, N., et al. (2003). Expression, characterization, and biologic activity of recombinant human lactoferrin in rice. Journal of Pediatric Gastroenterology and Nutrition 36(2), 190–199. doi: 10.1097/00005176-200302000-00007.

Tanasienko, I.V., Yemets, A.I., Pirko, Y.V., Korhkovyy, V.I., Abumhadi, N., and Blume, Y.B. (2011). Generation of transgenic barley lines producing human lactoferrin using mutant alpha-tubulin gene as the selective marker. Cytology and Genetics 45(1), 1–6. doi: 10.3103/s0095452711010026.

Thomas, K., Aalbers, M., Bannon, G.A., Bartels, M., Dearman, R.J., Esdaile, D.J., et al. (2004). A multi-laboratory evaluation of a common in vitro pepsin digestion assay protocol used in assessing the safety of novel proteins. Regul Toxicol Pharmacol 39(2), 87–98. doi: 10.1016/j.yrtph.2003.11.003.

Tretter, V., Altmann, F., and März, L. (1991). Peptide-N4-(N-acetyl-β-glucosaminyl)asparagine amidase F cannot release glycans with fucose attached α1→3 to the asparagine-linked N-acetylglucosamine residue. European Journal of Biochemistry 199(3), 647–652. doi: 10.1111/j.1432-1033.1991.tb16166.x.

Tuse, D., McNulty, M., McDonald, K.A., and Buchman, L.W. (2024). A review and outlook on expression of animal proteins in plants. Front Plant Sci 15, 1426239. doi: 10.3389/fpls.2024.1426239.

Vianna, G.R., Cunha, N.B., and Rech, E.L. (2023). Soybean seed protein storage vacuoles for expression of recombinant molecules. Curr Opin Plant Biol 71, 102331. doi: 10.1016/j.pbi.2022.102331.

Wang, B., Timilsena, Y.P., Blanch, E., and Adhikari, B. (2019). Lactoferrin: Structure, function, denaturation and digestion. Crit Rev Food Sci Nutr 59(4), 580–596. doi: 10.1080/10408398.2017.1381583.

Zhang, Z., Coyne, D.P., Vidaver, A.K., and Mitra, A. (1998). Expression of human lactoferrin cDNA confers resistance to Ralstonia solanacearum in transgenic tobacco plants. Phytopathology 88(7), 730–734. doi: 10.1094/PHYTO.1998.88.7.730.

Zlatina, K., and Galuska, S.P. (2021). The N-glycans of lactoferrin: more than just a sweet decoration. Biochem Cell Biol 99(1), 117–127. doi: 10.1139/bcb-2020-0106.

